# A mucin-only hydrogel platform with tuneable macroporosity to model microbial interactions with mucus

**DOI:** 10.64898/2026.12.23.776137

**Authors:** Mink Sieders, Jared Popowski, Tetyana A. Pryshchepova, Andreas W. Ehlers, Mazi Jalaal, Sahar El Aidy

## Abstract

Mucus is a structurally heterogeneous interface between host tissues and the external environment, yet commonly used in vitro models often rely on synthetic polymers that introduce interactions absent from native mucus. Here, we develop a mucin-only hydrogel from methacrylated porcine gastric mucin (MucMA), photo-crosslinked into bulk gels and beads with tuneable mechanical properties. Polyethylene glycol induced aqueous two-phase separation during gelation yields macroporous beads, termed 4MBER, with interconnected voids and adjustable spacing between mucin-rich fibrils. Across a panel of gut-associated bacteria, interaction with MucMA are species-dependent, differing in surface association, spatial distribution and cell morphology, and 4MBER beads support deeper colonisation by *Akkermansia muciniphila* and higher recoverable bacterial counts than standard MucMA beads. Embedded fluorescent microspheres provide a quantitative readout of network compromise, allowing mucolytic activity to be assessed with cell-free extracts and live cultures. During anaerobic faecal fermentation, MucMA beads develop a microbial community distinct from that of the surrounding liquid, with the scaffold progressively fragmenting through extended fermentation. Together, these findings establish a tuneable mucin-only material for investigating microbial interactions with mucus-like interfaces, from monocultures to complex communities.

## Introduction

Mucus forms the interface between the human body and the external environment and mediates many of the interactions that take place across this boundary. Within the gastrointestinal tract (GIT), microbes occupy distinct niches along both the longitudinal and radial axes throughout health and disease [1–3]. Mucus plays a central role in regulating the transport of nutrients along the radial axis while preventing direct contact between microbes and the epithelium [4–6]. Over time, certain microbial taxa have adapted to this niche, gaining a competitive advantage through their ability to metabolize some of the diverse glycans found on mucins, the primary structural components of mucus [7, 8]. Mucins are large, cysteine-rich glycoproteins linked by disulfide bonds that form the structural basis of the mucus layer. In the GIT, mucus forms a bilayer whose compositions and properties vary along the longitudinal axis [4].

Bulk descriptions of mucus as a bilayer of defined thickness, however, can obscure the structural heterogeneity that microbes and particles encounter at smaller length scales [9, 10]. For example, nanoparticle probing and electron microscopy on cervicovaginal, colonic, and respiratory mucus have revealed coarser, granular architectures and larger pore sizes than might be inferred from bulk rheological measurements [11–13]. These structural properties also change in disease. Mucus can become less viscous on diseased tissue (i.e., tumours) or more concentrated in conditions such as cystic fibrosis [14, 15], whereas its fragmentation over polyps and carcinomas can leave the epithelium exposed to the luminal environment [16]. Modelling microbial interactions within their native mucosal niches therefore requires hydrogels that retain the defining features of mucus, particularly its mucin-rich chemical composition and viscoelastic gel structure [17, 18]. Existing models generally take one of three forms (i) liquid-like preparations of commercially available porcine gastric mucin (PGM) or bovine submaxillary mucin (BSM), (ii) solid surfaces coated with these mucins, or (iii) viscoelastic gel mimics designed to reproduce some of the rheological features of native mucus [15, 19–29]. The latter often rely on one or more co-polymers to provide the gel structure, with PGM or BSM added to approximate the glycoprotein composition of mucus. Reconstituted PGM and BSM alone, by contrast, do not reproduce the gel-like rheology of native mucus at physiologically relevant concentrations [30, 31]. Consequently, the mechanical properties of composite gels are governed largely by the added polymer rather than by the mucin network, while the co-polymer also introduces chemical components that are not native to mucus.

Studies using mucin-composite gels have shown that distinct microbial communities can form at the gel interface, resembling aspects of the spatial organization found along the radial axis of the GIT, from the lumen towards the epithelium/glycocalyx axis [22, 26, 32–35]. However, the presence of non-native biopolymers or synthetic polymers can also introduce microbial interactions that are not specific to mucin. This makes it difficult to distinguish mucin-niche specialists from more general biofilm formers that attach to a range of natural and synthetic polymers [17, 22, 29]. Added polymers may also alter microbial behaviours that depend on the physical properties of native mucus. For example, the motility of *Helicobacter pylori* is adapted to the pH-dependent rheology of gastric mucus, and may therefore be affected or restricted by changes in the surrounding polymer network [36–38].

Mucin-only hydrogels, herein defined as gels in which mucin (i.e. PGM) or a mucin derivative is the sole network-forming component, offer a way to address these limitations. Such materials have been prepared by directly crosslinking raw or purified mucins with genipin, which covalently links the protein backbone to form mucin-mucin networks, although complete network formation can require several days [39]. Alternatively, mucins can be functionalized with methacrylic anhydride (MA) to produce a methacryloyl-functionalised mucin (MucMA) hydrogel precursor where mucins may be covalently crosslinked directly into a viscoelastic gel, without need of additional co-polymers [40]. Related approaches include the preparation of spin-coated fibrous sheets, covalently crosslinked using glutaraldehyde, and many other chemistries are explored to achieve mucin-only gels [41–45]. These approaches, through avoiding co-polymers, allow the material properties to arise from a mucin-based network rather than from an added structural polymer. Despite this potential, mucin-only mucosal biomimetics remain underexplored in microbiology, and their application in experimental studies remains limited [40, 41, 46–48].

Here, we evaluate MucMA as a mucin-only model for microbial (anaerobic) culturing. We characterise and optimise visible-light-crosslinked MucMA hydrogels to obtain materials with tuneable mechanical properties while retaining a mucin-only composition, and assess their interactions with a panel of ten human gut commensals. We then engineer MucMA into macroporous beads, termed Macro-porous Mucin-only Mucosal Biomimetics for Enhanced Recruitment of Microbes (4MBER), whose interconnected pore network increases the surface area accessible to microbes and introduces an internal architecture relevant to microbial colonisation (Figure 1). These materials support species-specific patterns of colonisation and reveal distinct morphological responses among gut-associated bacteria. Finally, we use microsphere release from MucMA gels as a quantitative readout of mucolytic activity, and test the beads in an anaerobic faecal fermentation as a proof of concept for complex.

**Figure 1.**
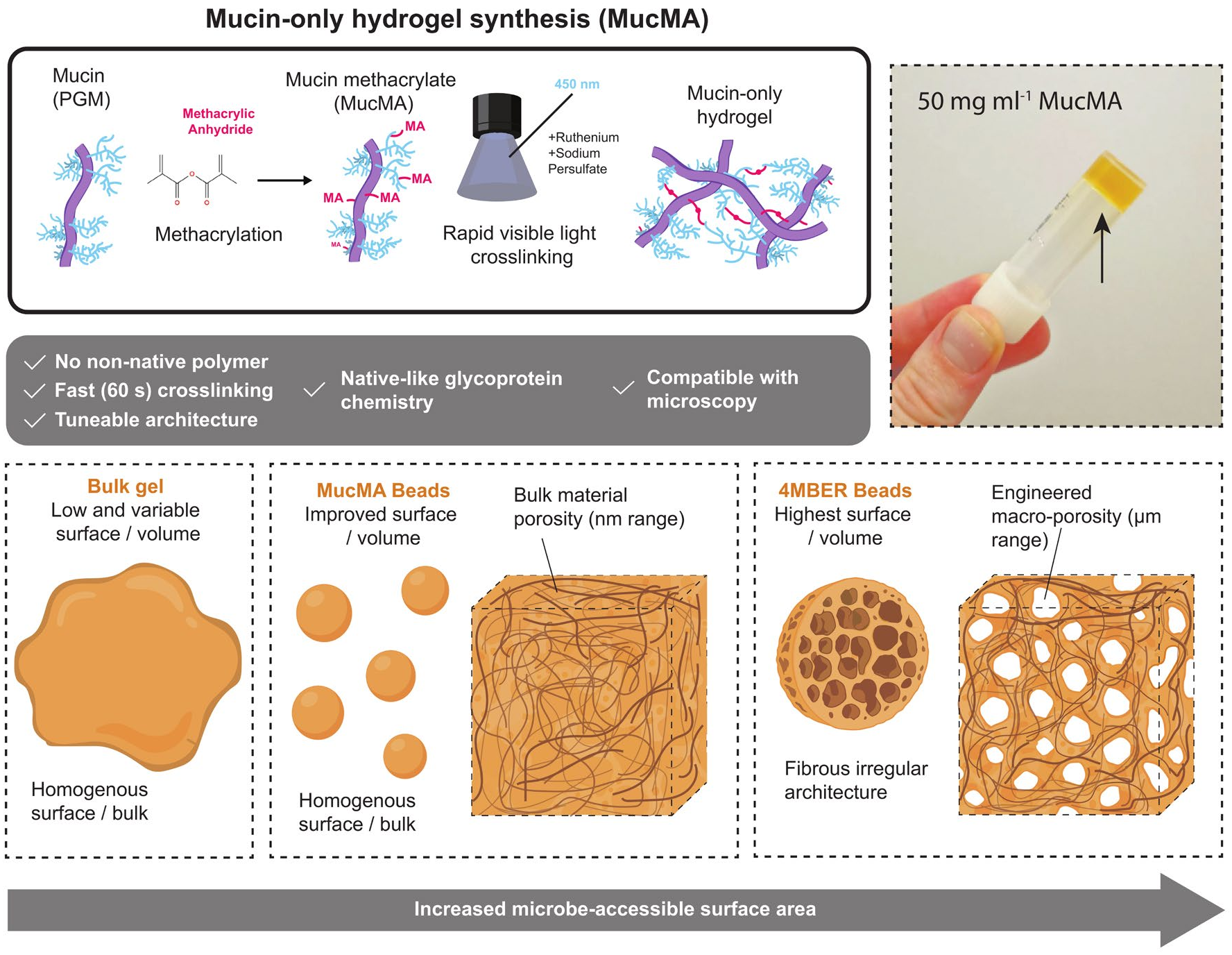
MucMA hydrogels provide a mucin-only platform for microbiological culturing with tuneable physiochemical properties. Mucin-only hydrogels are prepared from methacrylated porcine gastric mucin (MucMA), which is rapidly crosslinked using sodium persulfate (SPS) and ruthenium-based photo-initiator at 450 nm. Different gel architectures provide distinct levels of microbe-accessible surface area. The macroporous bead architecture (4MBER) increases the accessible internal surface area, while introducing a tuneable interconnected structure with defined pore spaces and mucin-rich fibrils.

## Results

### MucMA forms a chemically tuneable mucin-only hydrogel with mucus-relevant rheological properties

To obtain a hydrogel precursor derived exclusively from mucin, we functionalized semi-purified PGM (spPGM) with MA to yield MucMA (Figure 1). Successful functionalization was confirmed by ^1^H-NMR, and the degree of functionalization (DoF) was quantified by an optimized colorimetric ninhydrin assay. Across five independent batches, the DoF reached ∼ 98 % (Supplementary Text Section 1). We next explored the range of gel properties accessible by varying the parameters summarized in Table 1, changing one parameter at a time while keeping the others at their respective standard condition (Figure 2, Supplementary Text Section 2). Crosslinking reached saturation within 60 s of 450 nm LED (30 mW cm^-2^) illumination, while gelation required a minimum MucMA concentration of 30 mg ml^-1^. Above this concentration, the storage modulus (G’) appears to increase log-linearly with MucMA concentration (Supplementary Text Section 2, Supplementary Figure 2B). Notably, G’ depended non-monotonically on crosslinker concentration, peaking at 0.25 × (∼2-fold higher than 1 ×) before decreasing at 0.1 × (Supplementary Figure 2C; Supplementary Text Section 2).

**Table 1.**
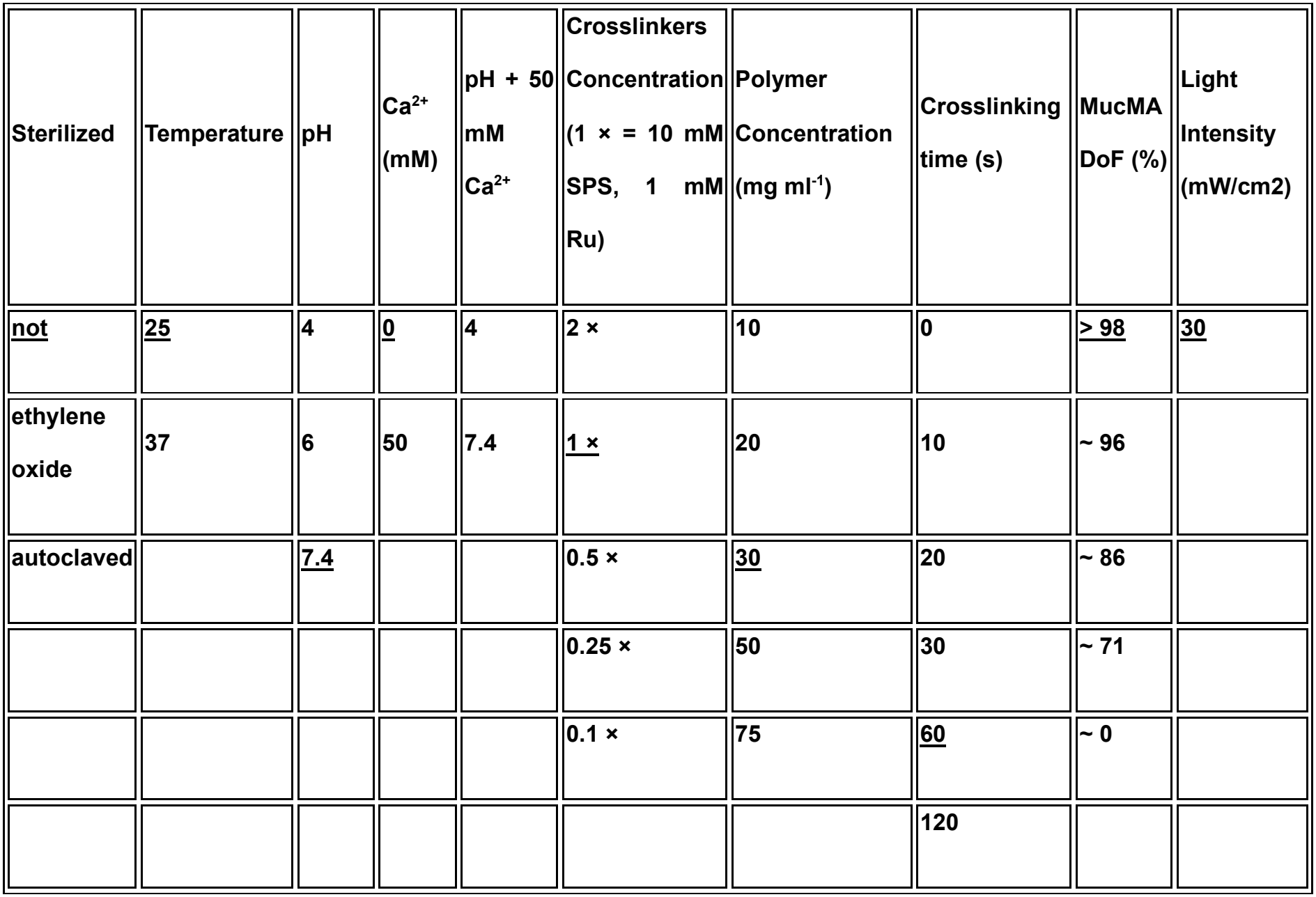
Examined conditions for rheological characterization. Standard conditions are underscored.

| **Sterilized** | **Temperature** | **pH** | **Ca<sup>2+</sup> (mM)** | **pH + 50 mM Ca<sup>2+</sup>** | **Crosslinkers Concentration (1 × = 10 mM SPS, 1 mM Ru)** | **Polymer Concentration (mg ml<sup>-1</sup>)** | **Crosslinking time (s)** | **MucMA DoF (%)** | **Light Intensity (mW/cm2)** |
|---|---|---|---|---|---|---|---|---|---|
| **not** | **25** | **4** | **0** | **4** | **2 ×** | **10** | **0** | **> 98** | **30** |
| **ethylene oxide** | **37** | **6** | **50** | **7.4** | **1 ×** | **20** | **10** | **~ 96** |  |
| **autoclaved** |  | **7.4** |  |  | **0.5 ×** | **30** | **20** | **~ 86** |  |
|  |  |  |  |  | **0.25 ×** | **50** | **30** | **~ 71** |  |
|  |  |  |  |  | **0.1 ×** | **75** | **60** | **~ 0** |  |
|  |  |  |  |  |  |  | **120** |  |  |

**Figure 2.**
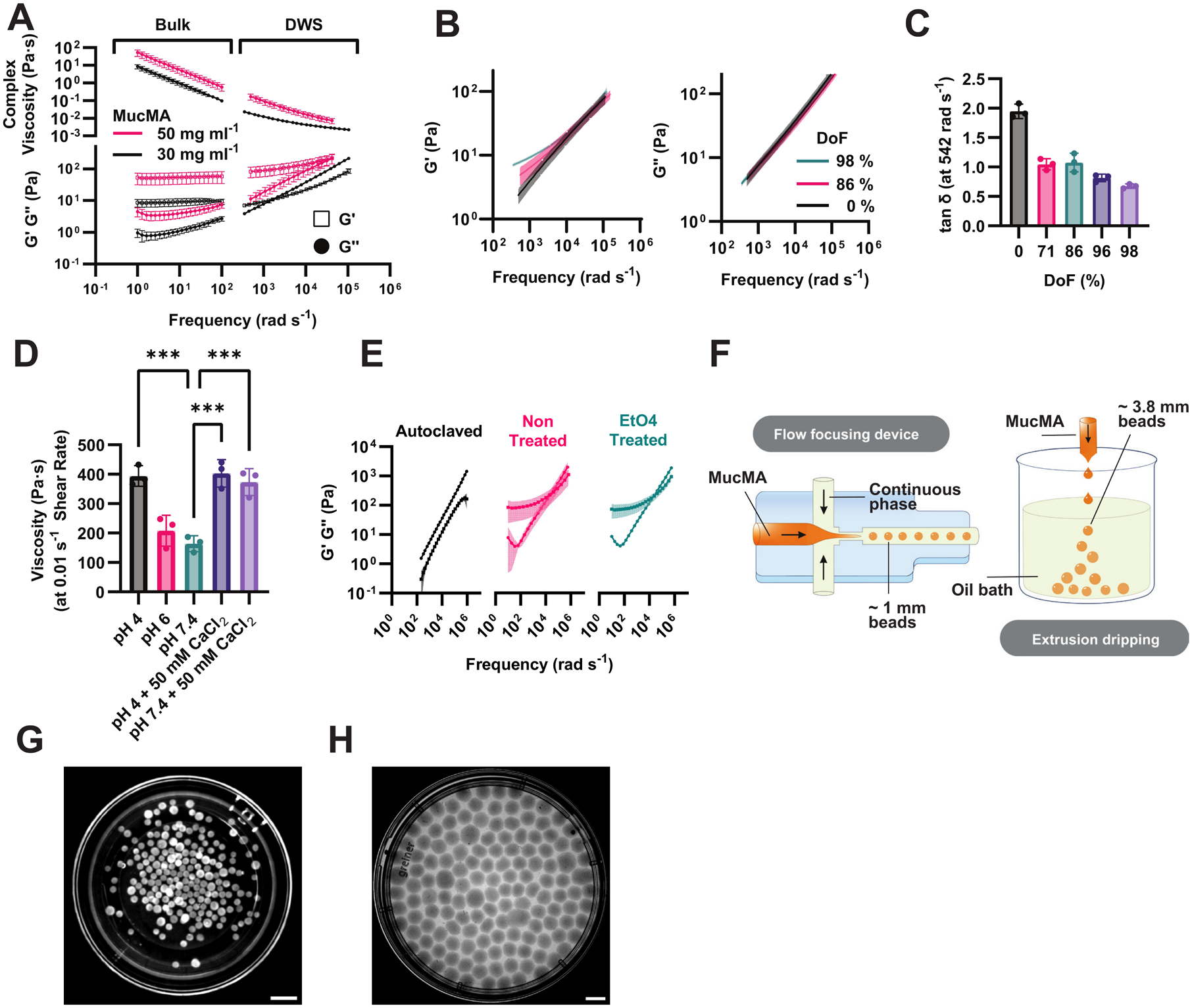
MucMA forms a chemically tuneable mucin-only hydrogel with mucus-relevant rheological properties, retains its rheology after sterilisation, and can be formed into beads. **(A)** Complex viscosity (top) and storage and loss moduli (G’, G”; bottom) as a function of frequency for MucMA gels at 30 and 50 mg ml^-1^, measured by bulk rheometry (left, 10^0^–10^2^ rad s^-1^) and by diffusing-wave spectroscopy (DWS, right, 10^2^–10^5^ rad s^-1^). **(B)** G’ (left) and G” (right) versus frequency, obtained by DWS, for gels prepared at constant concentration from MucMA of differing degree of functionalisation (DoF): unmodified spPGM (0 %), 86 % and 98 %. **(C)** Loss tangent (tan δ) at 542 rad s^-1^, the lowest frequency available for DWS across all samples, as a function of DoF. **(D)** Bulk rheology derived viscosity at a shear rate of 0.01 s^-1^ for gels equilibrated for 24 h in isosmotic universal buffer at pH 4, pH 6 and pH 7.4, and at pH 4 and pH 7.4 supplemented with 50 mM CaCl_2_. **(E)** DWS-derived G’ and G” versus frequency for gels from MucMA which was untreated or MucMA subjected to autoclaving (121 °C, 15 min) or to ethylene oxide sterilisation prior to solubilization; all gels prepared at 50 mg ml^-1^. **(F)** Two methods for producing MucMA beads: (i) droplet generation in a custom-built PMMA flow-focusing device, followed by in-line or batch crosslinking (left), and (ii) extrusion dripping of the precursor into an oil bath, followed by batch crosslinking (right). **(G)** Monolayer of ∼ 1 mm flow-focusing MucMA beads visualised with SYPRO Ruby using a transilluminator. **(H)** Monolayer of ∼ 3.8 mm extrusion-dripping MucMA beads imaged by optical transillumination. Scale bars, 5 mm. Data are presented as mean ± SD from three independently prepared gels per condition (*n* = 3). Group comparisons were made by one-way ANOVA with Tukey’s post-hoc test; *P < 0.05, **P < 0.01, ***P < 0.001.

We characterized MucMA gels across a broad frequency range, using diffusing wave spectroscopy (DWS, 10^2^ – 10^5^ rad s^-1^) and bulk rheometry (10^0^ – 10^2^ rad s^-1^). The two methods yielded consistent complex viscosity and moduli profiles for gels prepared at both 30 and 50 mg ml^-1^ (Figure 2A). Although DWS requires 2 % (w/v) tracer particles, complex viscosity and moduli are continuous where the two frequency windows meet, arguing against a severe tracer particle artefact. At a given MucMA concentration, the DoF set an upper limit on network stiffness. Gels prepared at the same concentration but with different DoF values (86 % and 98 %) showed distinct rheological profiles across the investigated frequency range. Notably, the storage modulus increased with DoF, whereas the loss modulus remained constant (Figure 2B). The difference was also reflected in the loss tangent at the lowest available frequency accessible for each DoF replicate (542 rad s^-1^), which decreased with increasing DoF from ∼ 2.0 for unmodified spPGM to ∼ 1.0 at 71 – 86 % and ∼ 0.7 at 98 % (Figure 2C). Full moduli and complex viscosity sweeps across the full DoF series are provided in Supplementary Text Section 2.

Despite covalent crosslinking, the mechanical properties of MucMA gels remained dependent on both pH and Ca^2+^. Following prolonged swelling in isosmotic solutions buffered at pH 4, 6, or 7.4, the complex viscosity at 0.01 Hz was ∼ 400 Pa·s at pH 4, about twofold higher than at pH 6 (∼200 Pa·s) and about 2.5-fold higher than at pH 7.4 (∼150–170 Pa·s) (Figure 2D, P < 0.001). Supplementation with 50 mM CaCl2 raised the complex viscosity at pH 7.4 to ∼370 – 400 Pa·s (P < 0.001; Figure 2D), similar to that of unsupplemented gels at pH 4. In contrast, calcium did not significantly alter the viscosity of gels at pH 4 (P = 0.99, Figure 2D). These responses suggest that the non-covalent interactions underlying the pH- and Ca²⁺-dependent properties of native mucins persist in the crosslinked network. A possible explanation for why calcium had no additional effect at pH 4 is protonation of carboxyl groups at low pH, which would reduce the number of sites available for calcium-mediated interactions. Full moduli, shear-rate- and shear-stress-dependent behaviour of MucMA gels equilibrated at different pH and CaCl_2_ is provided in Supplementary Text Section 2.

For use in microbiological culture, gels must withstand sterilization without changes in their mechanical properties. Autoclaving (121 °C, 15 min) abolished the low-frequency elastic plateau and produced G” exceeding G’ across the entire DWS-accessible frequency range (Figure 2E). In contrast, ethylene oxide-treatment of lyophilized MucMA produced gels with storage and loss moduli indistinguishable from untreated controls.

Bulk gels provide a relatively small interfacial area compared with their volume, which limits the available surface area for microbial culturing. Taking advantage of the penetration of visible light through the MucMA gels, we produced beads by water-in-oil emulsification. Bead diameter was fixed at one of two values, depending on the technique used to generate them: d = ∼ 1 mm with a custom-built flow-focusing device or d = ∼ 3.8 mm by controlled extrusion dripping in an oil bath, followed by batch crosslinking (Figure 2F-H, Supplementary Text Section 3).

### MucMA bulk gels and beads support species-specific microbial interactions

To examine the interactions with MucMA, we assembled a panel of ten gut associated species spanning five phyla, including both motile and non-motile strains (Supplementary Table 3). Representative strains were selected either for their established association with mucus, as in the case of *Akkermansia muciniphila (Am),* or to represent common gut taxa not necessarily associated with the mucus layer, such as *Escherichia coli (Ec)* [49].

Before culturing on MucMA, we assessed the compatibility of the crosslinking component with bacterial growth across the species panel. In aerobic *E. coli* cultures, sodium persulfate (SPS) and ruthenium (Ru), which generate free radicals during crosslinking reaction, inhibited growth at high concentrations (Supplementary Figure 10). SPS caused dose-dependent inhibition even in the absence of LED exposure (Supplementary Figure 10), indicating that its effect was not restricted to the crosslinking reaction. Across the wider panel, exposure to 0.25 × concentrations of both crosslinkers, together with LED illumination, adversely affected the growth of some species. Growth of *Phocaeicola vulgatus* (*Pv), Bacteroides fragilis (Bf),* and Desulfovibrio desulfuricans (*Dd)* was completely inhibited under these conditions (Supplementary Figure 10). Reducing the crosslinker concentrations to 0.025 × alleviated these effects for all species except *D. desulfuricans,* which remained inhibited at this concentration (9.3-fold reduction, P = 0.0001). This screening assay exposed bacteria to crosslinkers in their respective growth media directly. In the gel preparations, by contrast, the initiators are incorporated into the MucMA precursor, consumed during crosslinking and subsequently partially removed by washing. We therefore used gels prepared with 0.25 × crosslinker concentrations for all subsequent microbial experiments and equilibrated them overnight in PBS before inoculation. Although residual initiator was not quantified, *D. desulfuricans*, the most sensitive species in the direct-exposure assay, grew particularly well on the washed gels, suggesting that its exposure to residual initiator or generated radicals was substantially lower than in screening condition.

As anticipated MucMA also provided a nutritionally accessible mucin source. In mucin-free Columbia medium, which does not support growth of *Akkermansia* on its own, *A. muciniphila* showed significantly greater growth in the presence of bulk MucMA gels, with OD_620 nm_ increasing from ∼ 0.03 to ∼ 0.11 after 24 h (Supplementary Figure 11, P < 0.05). Batch monocultures across the species panel further revealed distinct growth responses to MucMA. After 24 h, the abundance of *D. desulfuricans*, *A. muciniphila* and *Bifidobacterium longum (Bl)* increased, whereas *P. vulgatus and B. fragillis* growth was suppressed and *Mediterraneibacter gnavus (Mg)* showed a modest reduction. By 48 h the suppression of *P. vulgatus and B. fragillis* was no longer apparent, while *E. faecium* and *E. coli* increased growth. The stimulation of *A. muciniphila* and *D. desulfuricans* persisted, with *D. desulfuricans* reaching ∼ threefold higher density than the corresponding control (Supplementary Figure 11). These differences were mostly eliminated when the experiments were repeated in mucin-containing standardized medium (Supplementary Figure 11). One additional observation was the pronounced blackening of bulk gels incubated with *D. desulfuricans*, consistent with iron sulphide formation during mucin-associated sulfate reduction (Supplementary Figure 11).

We next examined microbial attachment at the MucMA bead interface by confocal-microscopy. In mucin-free medium, *A. muciniphila* formed dense, near-confluent layers along the bead surface, with no detectable cells in the bead interior (Figure 3A-B). Three-dimensional particle frequency adopted a pointed orientation, with one end appearing anchored in the MucMA, and the other outward into the z-axis (Supplementary Figure 12). Quantification of high-resolution confocal slices yielded an estimated surface counts of ∼ 6.97 ± 0.42 × 10^5^ cells mm^-2^ (0.7 cells per square micron) in mucin-free medium. This was ∼ 77-fold higher than the counts measured in mucin-containing medium (9.04 ± 1.62 × 10^3^ cells mm^-2^), which nevertheless remained significantly above the sparse fluorescence background of blank uninoculated negative control (NC) beads (P < 0.001 to P < 0.0001; Figure 3C).

**Figure 3.**
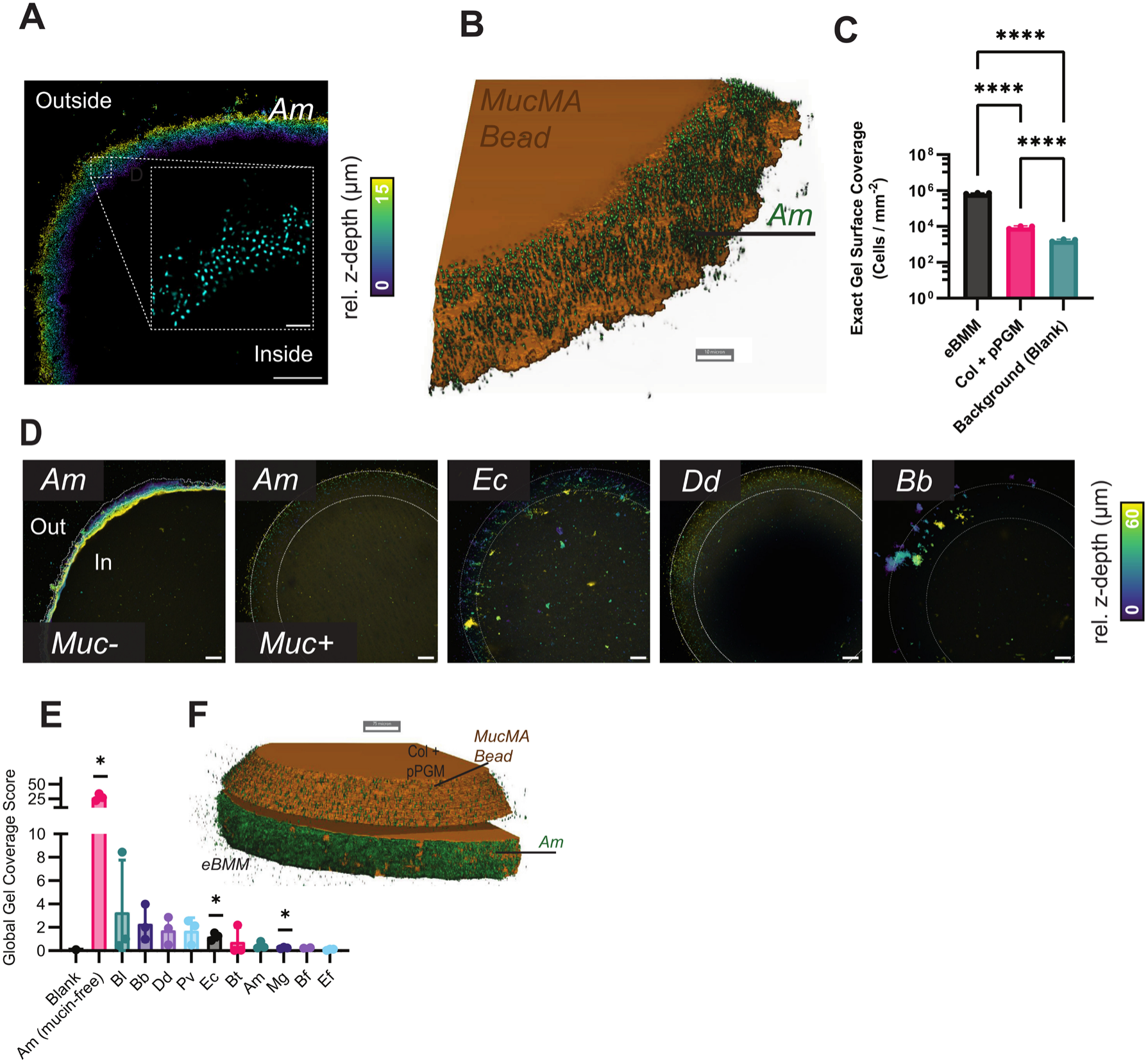
MucMA bead (1 mm) interfaces show species-specific and medium-dependent patterns of bacterial association. **(A)** Maximum-intensity projection of a 14.25 µm confocal stack through the edge of a MucMA bead colonised by *A. muciniphila* (Am) in mucin-free eBMM, colour-coded by z-depth relative to the bottom of the stack. Cells are distributed along the bead curvature and are restricted to the outer surface. Inset: cropped single slice from the middle of the stack. Main scale bar, 20 µm; inset scale bar, 5 µm. **(B)** Three-dimensional rendering of the bead surface shown in **A**, with the surface derived from thresholded MucMA fluorescence (bead, orange; cells, green). Scale bar, 10 µm. **(C)** Absolute single-cell surface counts (cells mm^-2^) for *A. muciniphila* (Am) grown on MucMA beads in mucin-free eBMM or mucin-containing Columbia medium supplemented with porcine gastric mucin ( pPGM), compared with uninoculated beads processed using the same image-analysis pipeline. Uninoculated beads indicate the background signal arising from MucMA fluorescent. Values are log-normalised means ± SD of 3 replicate beads (log transformed on the individual bead level). **(D)** Representative depth-coded maximum intensity projections of 60 µm stacks through MucMA bead interfaces for *A. muciniphila* (Am) in mucin-free (Muc−) and mucin-containing (Muc+) medium, and for *E. coli* (Ec), *D. desulfuricans* (Dd) and *B. breve* (Bb) in the indicated media. Scale bars, 50 µm. **(E)** Image-derived global bead intensity score across the commensal panel and uninoculated control, calculated from bead-interface confocal stacks. Bars represent the median of three replicate beads. Association was assessed relative to the uninoculated control using a one-sample t-test. **(F)** Three-dimensional rendering of a representative *A. muciniphila* (Am)-colonised MucMA bead cultured in mucin-free eBMM, sectioned to show that colonisation is restricted to the liquid-exposed bead surface (bead, orange; cells, green). Scale bar, 75 µm. These experiments used exclusively 1 mm flash-frozen MucMA beads. All confocal images were stained with SYTO-9 (DNA). Significance comparisons in C were performed using one-way ANOVA followed by Tukey’s post-hoc test. *P < 0.05, **P < 0.01, ***P < 0.001, ****P < 0.0001.

Extending the analysis across the bacterial panel revealed distinct patterns of bead colonization (Figure 3D, Supplementary Figure 13). *D. desulfuricans* and *E. coli* were less restricted to the bead perimeters, with cells distributed throughout the outer shell. This distribution is consistent with limited penetration of the MucMA network, potentially facilitated by flagellar motility (Figure 3D, Supplementary Figure 13). We find that a motile CFP fluorescent *E. coli* strain could not penetrate MucMA bulk gels cast at > 30 mg ml^-1^, but were clearly visible deep within the substrate in solutions at 20 mg ml^-1^ (Supplementary Figure 14). As observed in bulk gels, *D. desulfuricans* also caused pronounced blackening of MucMA beads, which may have contributed to reduced light penetration into the bead centre during confocal microscopy imaging limiting our understanding of what occurs in the bead bulk (Supplementary Figure 13). Both *Bifidobacterium breve* (*Bb*) and *B. longum* attached as large multicellular aggregates on the bead exterior, rather than as dispersed individual cells, a distinct mode of interaction with the same interface (Figure 3D, Supplementary Figure 13).

To compare colonization across species with different spatial distributions and aggregation patterns, we apply a z-stack derived global bead edge-intensity analysis (see methods). Unlike single-cell level quantification as a unified metric, this approach captures the overall extent of bead-associated fluorescence in proximity to the bead surface and can therefore accommodate both dispersed cells and multicellular aggregates (Figure 3D). The analysis distinguished *A. muciniphila* grown in mucin-free medium from the other species, which showed substantially lower levels of bead-associated signal (Figure 3E). Among these lower-signal species, *E. coli* and *M. gnavus* showed significantly positive signals in a one sample t-tests, whereas the *bifidobacteria*, *P. vulgatus,* and *D. desulfuricans* showed positive but more variable MucMA-adherence across replicates bead edges (Figure 3E). Using a image-based microbial bead-coverage metric designed for *A. muciniphila* specifically (methods), we find that full coverage of the bead edge is dependent on the concentration of beads in the medium and incubation time (Supplementary Figure 15). Large quantities (10 × 3.8 mm MucMA in 1 ml) yields increasing bead coverage over the course of 1 week, whereas higher average coverage can be obtained with fewer beads in a shorter incubation period, similar to the complete coverage observed in our 1 mm bead *A. muciniphila* fermentations (Figure 3A).

We benchmarked the microscopy-derived edge intensity measure against conventional crystal violet (CV) assays using MucMA beads and a subset of the bacterial panel (Supplementary Figure 13), the CV assay partly reproduced the microscopy results, detecting significant bead association for significance for *D. desulfuricans* and *A. muciniphila, but* not for *E. coli* and *B. breve*. Neither method reliably distinguished *A. muciniphila* cultured in mucin-containing medium from the background signal, consistent with the sparse colonization observed under this condition by confocal microscopy (Figure 3D, 3F).

### Engineering a macro-porous mucin-only architecture

Native mucus exhibits a heterogenous, granular architecture rather than a uniform structure. Neither bulk MucMA gels nor MucMA beads reproduce this internal organization. We first explored flash freezing as a means of introducing porosity, which yielded median pore sizes ranging 8.48 – 13.41 µm across different batches (Supplementary Figure 16, mean median pore size across batches = 10.78 ± 1.18 µm). However, three-dimensional reconstructions showed that the pores predominantly formed blind-channels rather than an interconnected network, where *A. muciniphila* remained strictly confined to the bead surface (Supplementary Figure 16). We therefore turned to liquid–liquid phase separation, using PEG to generate aqueous two-phase systems (ATPS) with MucMA (Figure 4A-B). ATPS could be obtained through tuning concentrations of both mucin and PEG, and requires approximately 3.25 % (w/v) PEG at 5 % (w/v) pPGM (Figure 4B).

**Figure 4.**
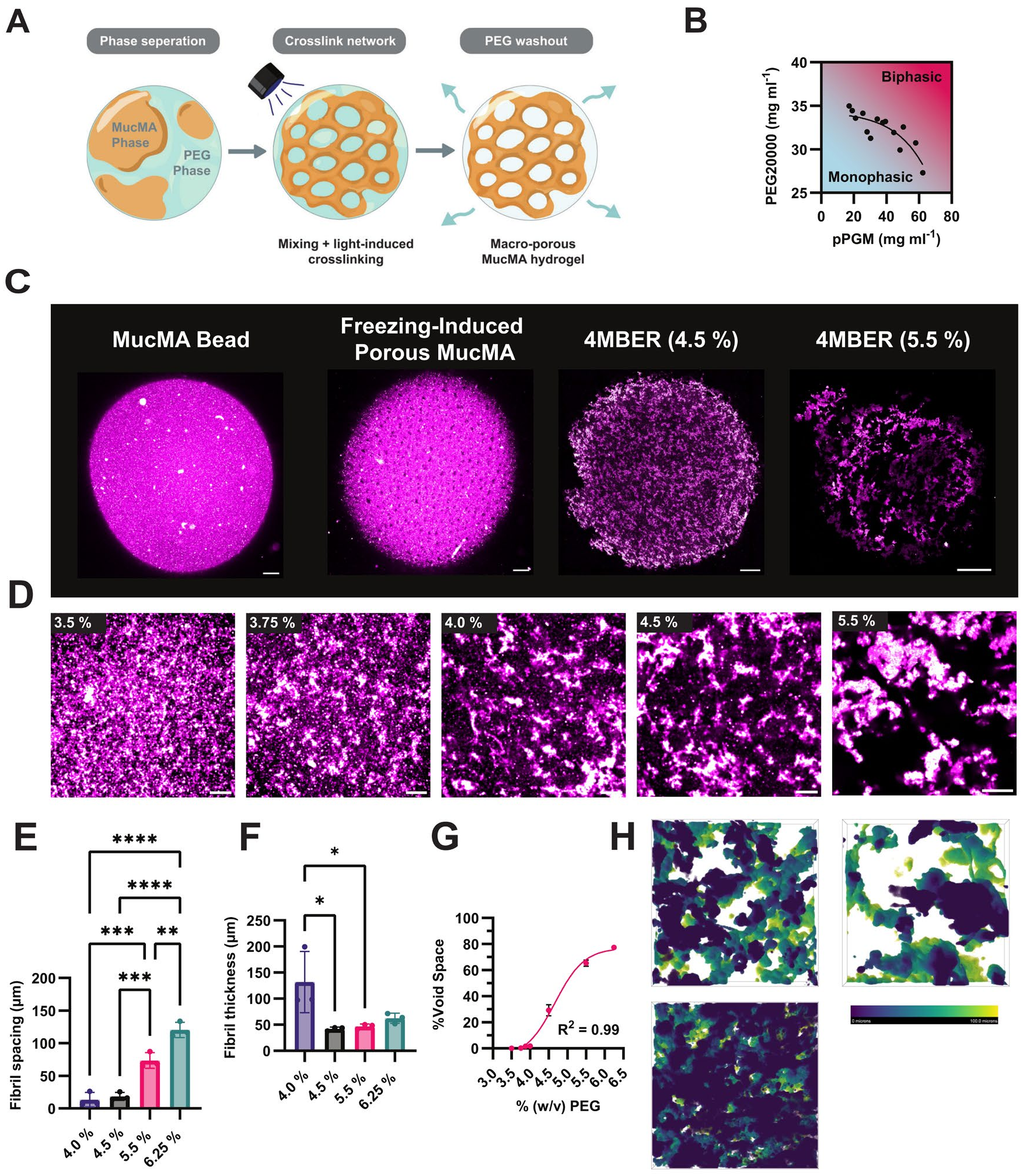
PEG-driven liquid–liquid phase separation generates a macro-porous mucin-only scaffold (4MBER) with tuneable network architecture. **(A)** Schematic of 4MBER formation: MucMA and PEG are mixed to induce phase separation; the resulting morphology is arrested by rapid light-induced crosslinking of the mucin-rich phase. The non-crosslinked PEG-rich phase is subsequently removed by washing, leaving a macroporous mucin-only hydrogel. **(B)** Cloud-point phase diagram of pPGM and PEG. Compositions below the fitted curve are monophasic, whereas those above it are biphasic. **(C)** Representative confocal xy-stitched slices of whole beads stained with SYPRO Ruby: a 1 mm MucMA bead, a flash-frozen 1mm MucMA bead with freezing-induced porosity, and 4MBER beads prepared at 4.5 % and 5.5 % (w/v) PEG. Scale bars, 50 µm (1 mm bead images) and 500 µm (4MBER bead images). **(D)** Representative confocal images of bulk gel sections prepared at 3.5, 3.75, 4.0, 4.5 and 5.5 % (w/v) PEG and stained with SYPRO Ruby. Scale bars, 50 µm. **(E)** Mean spacing between mucin-rich fibrils and **(F)** mean fibril thickness, determined by local-thickness analysis of z-stacks. **(G)** Void fraction, defined as the percentage of pixels below a slice-mean-normalised intensity threshold and averaged across all slices in each stack, as a function of PEG concentration. The data were fitted with a sigmoidal least-squares fit (R^2^ = 0.99) which approaches a plateau at 77 % (fitted top; 95 % CI 71–85 %). **(H)** Depth-coded three-dimensional renderings of the segmented void phase in representative 4MBER gels. Data are derived from three independently prepared gels or beads per condition and are presented as mean ± SD. Group comparisons were performed using one-way ANOVA with Tukey’s post-hoc test; *P < 0.05, **P < 0.01, ***P < 0.001, ****P < 0.0001.

Similar approaches have previously been used successfully to create biphasic PEG/gelatin systems [50]. We reasoned that crosslinking MucMA within the phase-separated state, followed by removal of the PEG-rich phase, would preserve the demixed morphology within a covalent crosslinked mucin network. This approach yielded the structures we term macroporous mucin-only mucosal biomimetics for enhanced recruitment of microbes (4MBER; Figure 1, 4A).

The resulting architecture differed markedly from that of conventional MucMA beads (Figure 4C). Standard MucMA beads appeared uniform in cross-section, with a smooth perimeter, while flash-frozen beads contained only sparse discrete pores. In contrast, 4MBER beads exhibited an interconnected network of mucin-rich fibril and voids extending throughout the bead. At higher PEG concentrations (5.5 %), the network became coarser, with thicker, more widely spaced aggregates and an increasingly irregular bead outline (Figure 4C). The same concentration-dependent changes were visible in bulk gels, where increasing PEG content produced progressively greater separation between the mucin-rich phase and the surrounding void space (Figure 4D). Quantitative analysis of gel cross-sections confirmed a sharp increase in void fraction above 4.0 % (w/v) PEG, whereas gels prepared at lower concentrations contained little distinguishable void space (Figure 4G). The void fraction approached a plateau of 77 % (95 % CI 71 – 85 %) at the highest PEG concentrations tested (6.25 %), with the overall relationship appears well described by a sigmoidal fit (R^2^ = 0.99; Figure 4G).

We further examined the internal architecture using dedicated z-stacks of gels with high void fractions. Mean fibril spacing increased from approximately 13.46 ± 11.10 to 18.54 ± 6.15 µm at 4.0 -4.5 % PEG to 73.48 ± 12.11 µm at 5.5 % PEG and approximately 120.5 ± 11.72 µm at 6.25 % PEG (Figure 4E). Fibril thickness, by contrast, did not increase significantly, remaining on average within the range of 42 – 62 µm across 4.5 – 6.25 % PEG (Figure 4F). The apparently greater and more variable thickness measured at 4.0 % PEG reflects the largely continuous, incompletely phase-separated structure at this concentration. Increasing PEG concentrations primarily increased the spacing between mucin-rich fibrils, opening the network without a corresponding increase in fibril thickness (Figure 4H).

### Macro-porous architecture facilitates higher gel-associated counts and alters microbial colonization and phenotype

We next cultured *A. muciniphila* in mucin-free medium on standard MucMA beads and different 4MBER formulations. Cell membranes were stained with FM4-64 to avoid interference MucMA fluorescence, which was particularly pronounced in 4MBER beads (Figure 5A, Supplementary Figure 13). On standard 3.8 mm MucMA beads, attached cells appeared as compact diplococci bodies distributed across the outer surface, consistent with the SYTO-9 imaging previously performed on flash-frozen 1 mm beads (Figure 3A, Figure 5A). In contrast, cells on 4MBER beads were distributed throughout the porous network, lining pore walls and extending along mucin fibrils. A substantial fraction of *A. muciniphila* cells appeared elongated, with some adopting branched or filamentous outlines that followed the loosely associated mucin at the pore margins (Figure 5A-C). Depth coded images showed cells distributed from the bead bottom to at least 60 µm into the 4MBER scaffold, indicating that colonization was not restricted to the outer surface. Faintly fluorescent structures were also visible throughout the beads, but were not observed in standard MucMA. We hypothesize that the macroporous architecture, together with the associated cell layer, scatters light much more strongly than standard MucMA, which is comparatively transparent (Supplementary Figure 17). Limited light penetration has also been reported in other macroporous gel systems [50]. The morphological changes observed for *A. muciniphila* were not apparent when *E. coli* or *B. thetaiotaomicron* (Bt) were cultured on 4.5 % 4MBER substrates, and their colonization patterns were broadly consistent with those observed previously on 1 mm beads, though the 4MBER platform is not exhaustively characterized against *E. coli* or *B. thetaiotaomicron* (Supplementary Figure 18). *B. thetaiotaomicron* was nevertheless detected within the 4MBER network and remained visible after washing, both attached to the scaffold and as non-adherent cells within or near the network. By comparison, *A. muciniphila* appeared more strongly associated with the scaffold, with few non-adherent cells detected within the network at PEG concentrations below 5.5 % (w/v) (Figure 5A, Supplementary Figure 18).

**Figure 5.**
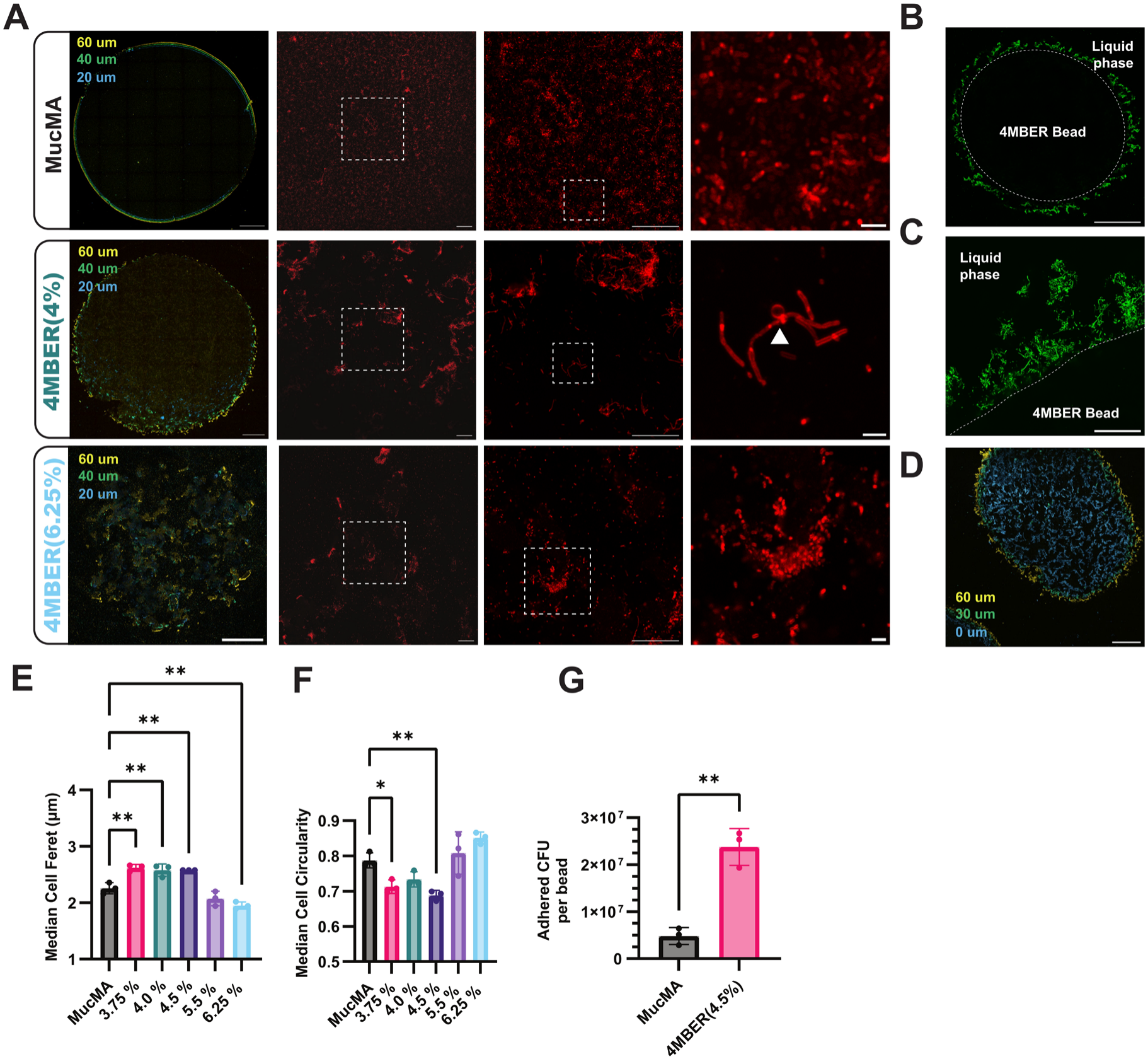
Macroporous MucMA architecture alters the spatial distribution and morphology of *A. muciniphila* and increases recoverable bead-associated CFUs. **(A)** Representative confocal images of MucMA beads cultured with *A. muciniphila* (Am) in mucin-free eBMM for 2 days and stained with FM4-64. Images show regular 3.8 mm MucMA beads (top) and 4MBER beads prepared with 4 % (middle) and 6.25 % (w/v) PEG (bottom). Maximum-intensity projections are colour-coded according to z-depth relative to the bottom of the bead (20, 40 and 60 µm as indicated). Images progress from the whole bead edge (left) to increasingly magnified fields at the bottom-facing surface (right); the field shown in the following panel is indicated by a box. The white arrow indicates a spheroid envelope, observed either as a bulge associated with a cell filament or as an externalised vesicle-like structure, ∼ 2-3 µm in diameter. Scale bars, 500 µm (column 1), 50 µm (column 2, 3), 5 µm (column 4). **(B)** Maximum-intensity projection through the perimeter of a 4MBER bead (3.75 % PEG) colonised by *A. muciniphila* (Am) and stained with SYTO-9. The dashed line marks the gel-liquid interface. Scale bar, 500 µm. **(C)** Magnified view of the interface in (**B)**, showing cells associated with mucin fibrils and extending into the liquid phase rather than forming a continuous surface layer. Scale bar, 50 µm. **(D)** Depth-coded maximum intensity projection of a whole *Am*-colonised 4MBER (3.75 % PEG) bead, showing cells distributed from the bottom face to 60 µm into the scaffold, highlighting the patterned bead edges covered by Am. Scale bar, 500 µm. **(E)** Median cell Feret diameter and **(F)** median cell circularity of bead-attached *A. muciniphila* (Am), measured from single confocal sections at the bottom face of the bead, for standard MucMA beads and for 4MBER beads prepared at 3.75 - 6.25 % (w/v) PEG. Each data point represents the median from one bead; on average 2288 ± 3626 cells were analysed per bead across all conditions. **(G)** Recoverable viable bead-associated bacteria, expressed as CFU per bead following enzymatic release from the scaffold, for standard MucMA and 4MBER beads prepared with 4.5 % PEG. Data are from three independently prepared beads per condition and are presented as mean ± SD of bead-level medians. CFU counts are obtained from three independent fermentations, each containing three separate beads in the fermentation tube. CFU per bead were log normalized before statistical comparison. Group comparisons were performed using one-way ANOVA with Tukey’s post-hoc test, and the two-group comparison in G was performed using an unpaired two-sample t-test; *P < 0.05, **P < 0.01, ***P < 0.001.

Cell size and shape measurements across independent beads supported our observations (Figure 5E, F, Supplementary Figure 18). Median Feret cell diameters increased from 2.26 ± 0.10 µm on MucMA beads to 2.66 ± 0.06 µm, 2.58 ± 0.11 µm and 2.58 ± 0.00 µm on 4MBER prepared at 3.75 %, 4 % and 4.5 % PEG respectively (P < 0.05 to P < 0.01 compared to standard MucMA). In parallel, median circularity decreased from 0.77 to 0.685, 0.72 and 0.675 across the same conditions (P < 0.05 to P < 0.001) (Figure 5E, F). Although modest in absolute terms, these shifts were consistent across the three replicate beads per condition and coincided with the appearance of an elongated subpopulation that was not observed on standard MucMA beads (Figure 5A). The cell population on 4MBER beads also induced highly irregular forms alongside cells with more typical morphology, contributing to the broad distribution of measured cell shapes. At higher PEG % 4MBER substrates the elongation stops, and median cell size of the population drops to that comparable of normal MucMA beads (Figure 5A, E, F). In these high void space gels (5.5 % and 6.25 %, Figure 4) after washing a substantial population of planktonic *A. muciniphila* cells still remain in the void of the scaffold, something not observed in 4MBER gels at ≤ 4.5 % (w/v) PEG. The void space likely acts as a cell reservoir. Cells remain planktonic within the bead pores but are poorly exchanged with the bulk during washing, so they can be retained without necessarily adhering to the MucMA network (Figure 5A). These planktonic cells could be responsible for skewing the adhered population size, as these are not filtered out in this analysis and have a smaller size. We suspect that due to extremely fine-grained porosity characterized by ≤ 4.5 % (w/v) PEG gels this morphology is induced, though a mechanism is not readily apparent. To assess whether residual PEG could account for the observed phenotypes, we separately cultured *A. muciniphila* across a PEG concentration series. Cell sizes did not significantly rise with increasing PEG concentrations, whereas increasing PEG concentrations significantly inhibited growth (Supplementary Figure 19).

Whole-bead reconstructions and SYTO-9 maximum intensity projections of bottom and edges of 4MBER beads further showed cells following the porous architecture rather than forming a continuous surface layer, obscured by deeper light penetration into the narrow pore 3.75 % 4MBER substrate as indicated by the sharp fluorescent signal cutoff upon entering the bulk bead (Figure 5B, D). Across the 4MBER replicates, we also observed spheroid structures, either incorporated into cell filaments as bulges or appearing as larger, externalized vesicle-like structures ∼ 2 - 3 µm in diameter (Figure 5A, white arrow). Because cell distribution within 4MBER beads was highly heterogeneous and bead morphology was irregular, we quantified recoverable viable bacteria by CFU plating following trypsin treatment and homogenization of the beads. This approach released bead-associated bacteria and dispersed cell aggregates before plating. The resulting counts showed a fivefold increase (P < 0.01) in recoverable CFUs per bead on 4MBER compared with standard MucMA beads (Figure 5G).

### MucMA enables quantitative assessment of mucolytic activity

Because MucMA contains no non-native polymer component, it provides a simplified substrate for assessing mucin degradation and can in theory be degraded until completing given the right fermentation conditions (Supplementary Figure 11). To quantify changes in network integrity, we incorporated fluorescent polystyrene microspheres (1 µm diameter) into bulk gels and following their release into the supernatant as a proxy for network compromise (Figure 6A). Microsphere release increased with cell-free extract (CFE) from *A. muciniphila* concentration across the range tested, with a linear fit yielding R^2^ = 0.87 (Figure 6B). At 1 mg ml^-1^, microsphere release approximately doubled relative to reaction buffer alone (P < 0.0001). A fourfold lower CFE concentration produced a smaller but still significant increase (P < 0.05; Figure 6C). The assay also distinguished between microbial extracts: CFE from *E. coli* produced a significantly smaller increase in microsphere release than *A. muciniphila* CFE at the same total protein concentration (1 mg ml^-1^) (Figure 6C). This difference suggests that the assay can distinguish extracts with different mucolytic activities, rather than simply reporting the effects of adding concentrated microbial CFE. Time-resolved measurements showed that most microsphere release occurred within the first 24 h, with little additional release thereafter (Figure 6E). As gel network rigidity depend on polymer concentration (Supplementary Text Section 2), we repeated the assay using MucMA gels prepared at 30, 40 and 50 mg ml^-1^. Microsphere release was detected across all three formulations, although absolute release and the ratio of signal to passive release differed between them (Figure 6D, Supplementary Figure 20).

**Figure 6.**
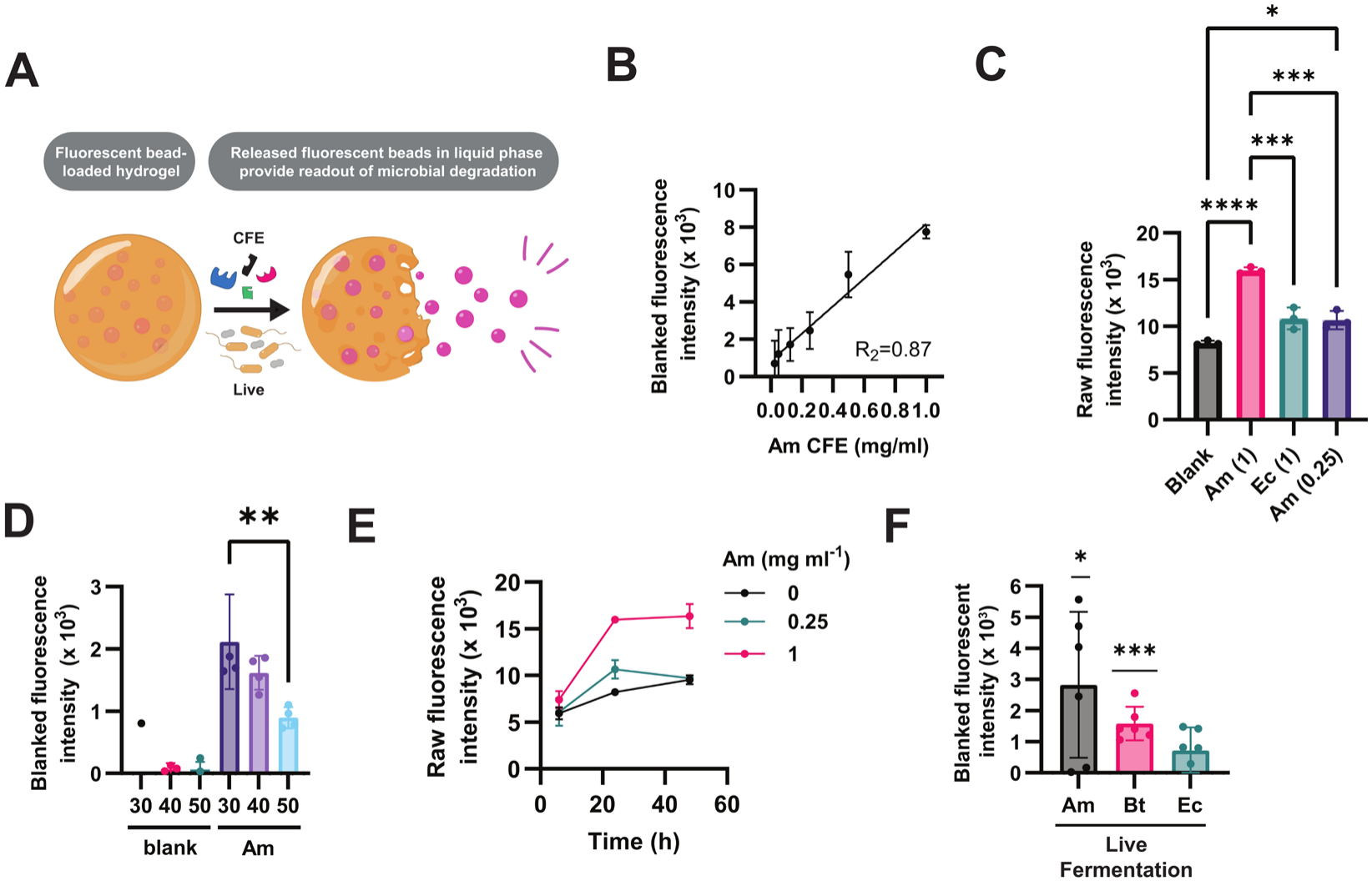
Microsphere release from MucMA gels provides a quantitative readout of mucin-network compromise by cell-free extracts and growing bacterial cultures. **(A)** Schematic of the assay: fluorescent polystyrene microspheres (1 µm) are incorporated into bulk MucMA gels, and their release into the supernatant is monitored as a proxy for loss of network integrity. As MucMA forms the network without a second, non-mucin polymer scaffold, microsphere release reports changes in the integrity of the mucin-based network. **(B)** Fluorescence released after 24 h as a function of *A. muciniphila* (Am) cell-free extract (CFE) concentration, with a linear least-squares fit (R^2^ = 0.87). **(C)** Fluorescence released after 24 h following exposure to reaction buffer alone (blank), *A. muciniphila* (Am) CFE at 1 and 0.25 mg ml^-1^, or *E. coli* (Ec) CFE at 1 mg ml^-1^. **(D)** Fluorescence released from gels prepared at MucMA concentrations of 30, 40 and 50 mg ml^-1^ following exposure to reaction buffer alone, or *A. muciniphila* (Am) CFE at 0.4 mg ml^-1^. **(E)** Time course of microsphere release over 48 h following exposure to *A. muciniphila* (Am) CFE at 0 (buffer only), 0.25 and 1 mg ml^-1^. **(F)** Fluorescence released after 72 h from microsphere loaded 3.8 mm MucMA beads incubated with growing cultures of A. muciniphila (Am), *B. thetaiotaomicron* (Bt) or E. *coli* (Ec). Values are blank-corrected by subtracting the signal from gels incubated in each species’ respective uninoculated medium. In CFE assays each condition and timepoint was assayed on three independently cast gels. For live fermentations included in F six independent gel beads were assayed. Sampling was destructive, each gel was measured only once. Data are presented as mean ± SD. Group comparisons were performed using one-way ANOVA with Tukey’s post-hoc test. In F, blank-corrected values for each culture were tested against 0 (no release above uninoculated medium) using a two-tailed one-sample t-test. *P < 0.05, **P < 0.01, ***P < 0.001, ****P < 0.0001.

We further assessed the assay in a live-cell configuration, by applying actively growing cultures of *E. coli*, B. *thetaiotaomicron*, and *A. muciniphila* directly to microsphere-loaded 3.8 mm beads and monitoring microsphere release into the supernatant during fermentation. As anticipated, *B. thetaiotaomicron* and *A. muciniphila* cultures produced a significant, though variable in the case of *A. muciniphila*, mucolytic signal after being blanked by their respective no-inoculation controls by 72 h of fermentation (P < 0.05; Figure 6F), indicating that the release detected using *A. muciniphila* CFE was also observed in the presence of intact, metabolically active cells at the gel surface. *E. coli*, which has a more limited mucin-degrading capacity, produced no significant release above the medium control over the same period, consistent with the CFE assay (Figure 6F). Together, these results establish two complementary assay configurations: the cell-free format allows dose- and species-dependent comparisons of mucolytic activity, whereas the live-cell format measures microsphere release during bacterial growth at the gel interface.

### MucMA beads support a distinct community in faecal fermentation

The colonization experiments described above were performed in monoculture, and therefore do not establish whether a mucin-only interface supports selective microbial association under competitive conditions. To address this, we introduced MucMA beads into an anaerobic batch fermentation of faecal slurry from a single donor, and followed the communities developing in the bead-associated and a surrounding liquid fractions. Five 3.8 mm beads were added per ml, and fermentations with and without beads were sampled over 72 h (Figure 7A). Across all timepoints, the bead-associated community differed from those in the surrounding liquid fractions (Figure 7B, 7C). From the first sampling point onwards (16 h), the three fractions diverged at the genus level. The bead-associated fraction consistently showed the least diversity, reaching its minimum at the earliest timepoint before recovering towards the liquid fractions by the end of the fermentation (Figure 7E, Supplementary Figure 21). The difference in ASV richness between the three fractions across all timepoints was statistically significant (Friedman test, P = 0.022), whereas the difference in Shannon diversity did not reach statistical significance (P = 0.091) (Figure 7E, Supplementary Figure 21). The two liquid fractions remained closely aligned throughout the experiment, suggesting that the bead addition did not alter the planktonic community beyond an increase in *Bacteroides* and *Parabacteroides* (Figure 7C, 7D). The initially low initial richness and diversity in the bead-associated fraction may reflect selective association with the mucin substrate, differences in the initial abundance of individual taxa, or the time required for community establishment.

**Figure 7.**
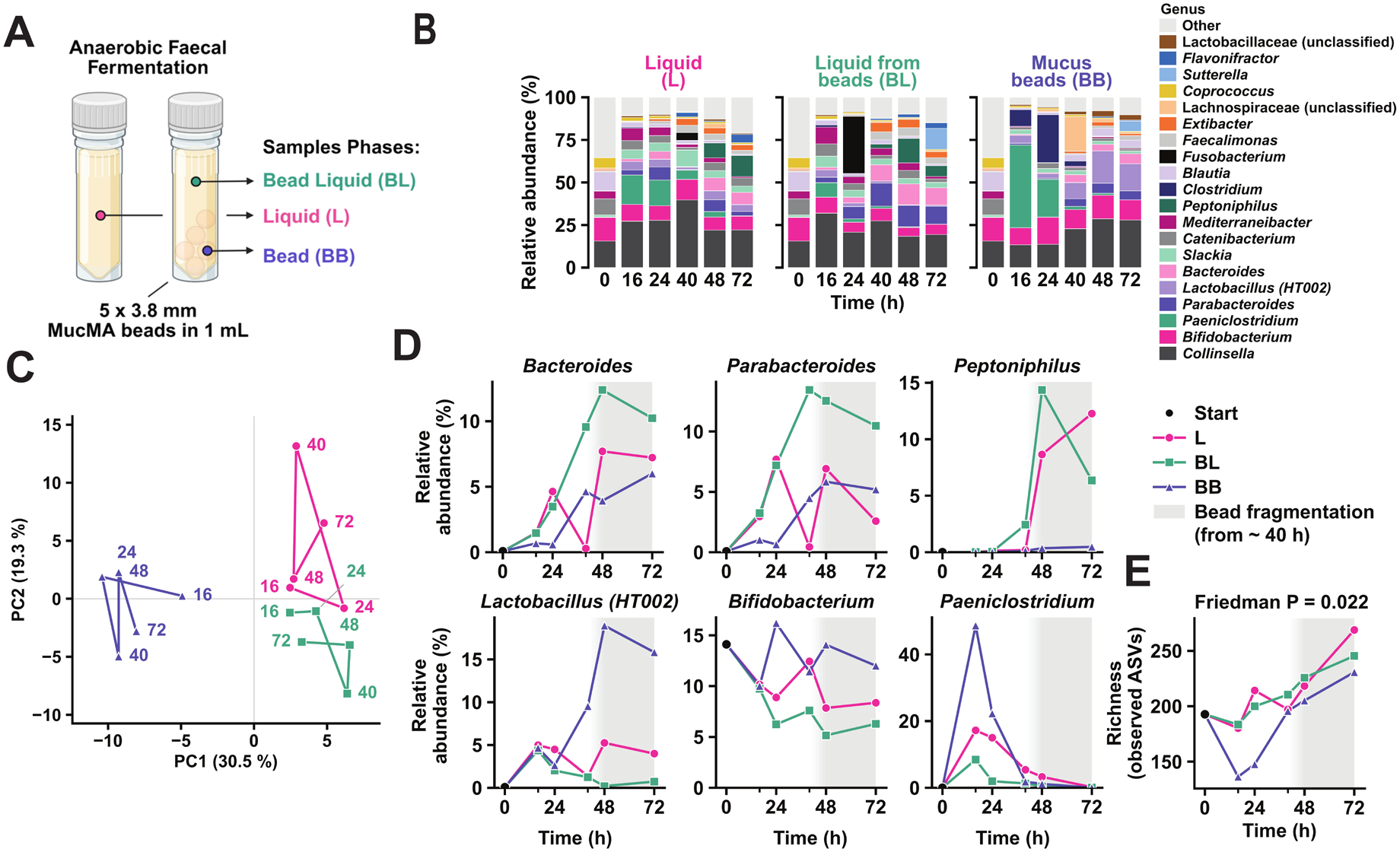
MucMA beads develop a bead-associated microbial community distinct from the surrounding liquid phase during faecal fermentation. **(A)** Schematic of the fermentation experiment. A single-donor faecal slurry (2.5 % w/v) was incubated anaerobically with or without five 3.8 mm MucMA beads per ml. Samples were taken at the start (0 h) and after 16, 24, 40, 48 and 72 h from three fractions: liquid from the bead-free culture (Liquid, L), liquid from the bead-containing culture (Bead Liquid, BL) and washed beads (Bead, BB). The 0 h sample is shared by all fractions. **(B)** Genus-level relative abundance over time. The 20 most abundant genera are shown at the highest obtained taxonomic annotation **(C)** PCA of CLR-transformed ASV profiles after removing variation associated with time (residuals of an RDA with time point as categorical predictor; time R^2^ = 0.51). Axis percentages refer to the residual variation. Fraction explained 42 % of the residual variation (21 % of total variation; partial RDA; P = 0.002, PERMANOVA on Aitchison distances). Numbers indicate hours of culture. **(D)** Relative abundance over time of selected genera that differed between the bead and liquid fractions. **(E)** Richness (observed ASVs, mean of 1,000 rarefactions to 26,385 reads) over time. The P value is from a Friedman test comparing fractions, with time point as subject (n = 5). In D and E, grey shading indicates macroscopic bead fragmentation, which started at approximately 40 h. Colours and symbols are the same in C–E. The fermentation was performed with material from a single donor (n = 1) and is presented as a proof of concept; no replicate-level statistics are implied beyond the Friedman tests reported in E.

The taxa contributing to this divergence were distributed differently between the bead and liquid fractions. The bead-associated fraction was initially dominated early by *Paeniclostridium*, which reached ∼ 48 % relative abundance at 16 h, while remaining a minor component of both liquid fractions. (Figure 7B, 7D). *Bifidobacterium* remained relatively abundant in the bead-associated fraction at later timepoints, when their abundance had declined in the liquid fractions. *Bacteroides* and *Parabacteroides* appeared more abundant in the liquid fraction of the bead-containing culture (Figure 7D), as expected given their ability to degrade the soluble mucins released from the MucMA beads. Genus-level trajectories for the remaining abundant taxa, including genera frequently associated with mucus, and a comparison of bead-versus-liquid enrichment are provided in Supplementary Figure 21.

The beads underwent progressive macroscopic fragmentation between 40 and 48 h (shaded in Figure 7D, 7E). Following this period, the bead-associated and liquid-associated communities become more similar. Accordingly, samples collected beyond this interval reflect a digesting scaffold rather than an intact round mucin bead interface, where it is likely that more mucins are released from the MucMA substrate and are available to the liquid fraction. As the concurrent increase in the relative abundance of *Bacteroides* and *Parabacteroides* was observed around this time, this suggests a possible contribution of these bacteria to scaffold degradation.

## Discussion

Mucus is both a physical interface and a microbial substrate, yet these two aspects are difficult to capture simultaneously in existing in vitro models. Here, we develop a mucin-only hydrogel system that combines tuneable material properties with susceptibility to microbial interaction and degradation. MucMA can be formed into bulk gels and beads with adjustable mechanical properties, and further organised into macroporous networks that alter the spatial distribution and morphology of colonising bacteria (Figures 4, 5). Because mucin itself forms the continuous scaffold, microbial interactions occur directly with the substrate rather than with a composite polymer matrix. This distinguishes MucMA from composite mucin models based on agarose, alginate, PEG or gelatin, in which the supporting polymer contributes to the mechanical properties of the material and may also influence microbial attachment and degradation. Consequently, observed microbial interactions may reflect responses to either the mucin or the supporting polymer, making their individual contributions difficult to resolve (Supplementary Figure 22; Supplementary Text Section 4). This limitation has been described in previous approaches to modelling mucosal interfaces, including mucin-agarose particles [22]. Although methacrylation and covalent crosslinking distinguish MucMA from native mucin, the absence of a second network-forming polymer reduces the ambiguity associated with composite systems.

The degradability of this network is an important feature rather than a limitation of the model. In composite systems, microbial degradation of the mucin component may leave behind a non-degradable polymer scaffold, which no longer represents the original mucus interface. Such models cannot fully capture the consequences of microbial activity when degradation extends to the loss of the mucin layer itself. In MucMA, by contrast, the mucin forms the continuous network, and its degradation directly affects the structure of the scaffold. Our observations support this distinction. *A. muciniphila* and *D. desulfuricans* showed evidence of growth supported by MucMA in mucin-free medium (Supplementary Figure 11), the microsphere-release assay detected network compromise following exposure to bacterial CFE (Figure 6), and MucMA beads progressively fragmented during faecal fermentation (Figure 7). These findings indicate that microbial activity can alter and disrupt the mucin-based scaffold, rather than simply remove exposed mucin from the outer shell of a persistent supporting matrix. This is particularly relevant when studying organisms that use mucin as a nutrient source, since degradation of the substrate is part of the interaction rather than an unwanted loss of the model. The microsphere assay does not, by itself, identify the chemical bonds being cleaved or distinguish glycan degradation from peptide-backbone degradation; nevertheless, it provides a functional readout of changes in the integrity of a mucin-only network.

The response of MucMA to pH and calcium further indicates that covalent stabilization does not eliminate all environmentally responsive interactions within the network. Changes in viscosity (Figure 2; Supplementary Figure 8) and rheological behaviour under these conditions are consistent with contributions from non-covalent interactions between mucin molecules, in addition to the covalent crosslinks introduced by methacrylation. MucMA thus retains some responsiveness to the chemical environment, while maintaining a covalently stabilized network.

Across the ten-species panel, association with MucMA was strongly species-dependent and did not follow a simple distinction between established gut commensals and other gut-associated bacteria. *A. muciniphila* showed the most pronounced association, with substantially greater surface intensity than the other species (Figure 3). *E. coli and M. gnavus* showed weaker but significant signals, whereas *bifidobacteria* predominantly formed multicellular aggregates rather than the more dispersed patterns observed for *A. muciniphila, E. coli* and *D. desulfuricans* (Supplementary Figure 13). These differences complicate direct comparisons of microbial association using image-derived edge-adhered cell counting, since the measured signal depends not only on the amount of associated biomass but also on its spatial organization. The weak and variable association of most *Bacteroides* species was notable given their frequent description as mucus-associated bacteria. However, mucin degradation and stable attachment to an intact mucin network are distinct traits. The ability to use released mucin glycans does not necessarily require persistent association with the substrate, and mucin-particle adhesion has also been reported to vary between strains within a species [21]. The relatively strong signal for *D. desulfuricans* in the crystal-violet assay (Supplementary Figure 13) is consistent with reports of *Desulfovibrio* spp. association with mucins [22, 51]; while its distribution within the outer bead region, also observed for *Ec* to a lesser extent, suggests that bacterial motility may contribute to access to the bead interior (Supplementary Figure 14).

The culture medium also influenced the extent of microbial association with MucMA. For *A. muciniphila*, the surface cell counts was ∼ 77-fold higher in mucin-free than in mucin-containing medium (Figure 3). Similarly, the growth effects observed with bulk MucMA gels were not apparent in mucin-containing medium. One possible explanation is that soluble mucin competes with the immobilized substrate for bacterial mucin-binding proteins, reducing attachment to the gel. Although this mechanism was not directly tested, the findings demonstrate that medium composition is an important experimental variable when measuring microbial association with mucin-based materials. Soluble mucin may therefore obscure interactions with the immobilized network and should be considered when designing and interpreting colonization assays.

The introduction of macroporosity provides a further means of controlling the physical context in which these interactions occur. PEG-induced phase separation generated an interconnected mucin-rich network whose void fraction increased sharply above 4.0 % (w/v) PEG and approached 77 % (Figure 4), while the mean spacing between mucin-rich fibrils increased from ∼ 13 to ∼ 120 µm without a corresponding increase in fibril thickness (Figure 4). This indicates that increasing PEG primarily opens the network rather than simply increasing the dimensions of its mucin-rich structures. The resulting 4MBER architecture differs from conventional MucMA beads, in which bacteria are largely restricted to the external surface. In 4MBER, *A. muciniphila* associated with pore walls and mucin fibrils at depths of at least 60 µm, and recoverable CFUs per bead were approximately fivefold higher than in standard MucMA beads (Figure 5). Thus, macroporosity increases the accessible internal area of the scaffold and supports microbial colonization beyond the bead surface.

The altered morphology of *A. muciniphila* on 4MBER further suggests that the architecture of the mucin substrate influences the interaction beyond simply increasing the available surface area. Cells associated with narrow pore margins and mucin fibrils were frequently elongated and occasionally branched, with some appearing to follow the underlying mucin structures (Figure 5; Supplementary Figure 18). The basis for these changes remains unclear, but mechanical confinement, altered mucin presentation at pore boundaries, or local physicochemical gradients generated during phase separation are possible explanations. Morphological plasticity in *A. muciniphila* has been described previously, including changes in cell shape in response to mucin concentration [52, 53]. Our observations extend these findings by showing that cell morphology also varies with the architecture and local concentration of the mucin-based substrate, although the contribution of individual physical and chemical factors remains unresolved. Several considerations are relevant when interpreting these findings. The photo initiator system was not biologically inert, and although reduced crosslinker concentrations and subsequent PBS equilibration mitigated growth inhibition, residual initiator was not quantified (Supplementary Figure 10). The macroporous structures are also considerably larger than the molecular mucin mesh, and light scattering limited confocal imaging depth. Finally, the use of PGM provides a reproducible starting material, but its glycosylation differs from that of human intestinal mucin. These considerations define the current scope of the model rather than negate its utility. Future work using human-derived mucins, defined multispecies communities and metabolic readouts will help establish how mucin composition and architecture influence microbial activity under more complex conditions.

Overall, MucMA provides a way to study microbial interactions with a mucin-based interface in which the substrate is also an active participant in the interaction. Its composition and architecture can be controlled independently of the microbial system, while its mucin network remains accessible to microbial attachment, utilization and degradation. Unlike composite gels, in which a synthetic scaffold may remain after the mucin has been degraded, MucMA allows degradation of the mucin network to alter the structure of the material itself. Together with the ability to vary its mechanical properties and internal architecture, this makes MucMA suitable for studying microbial colonization and mucin degradation within the same system. The model therefore allows us to examine not only where bacteria associate with mucin, but also how their activity affects the substrate they colonize. This is a key aspect of mucus-microbe interactions that is difficult to capture in models built around a non-degradable supporting polymer.

## Materials & Methods

### Reagents and solvents

Ethanol (96 %) was obtained from Merck. Phosphate-buffered saline (PBS) was prepared in-house by adding 2.7 mM KCl, 137 mM NaCl, 10 mM Na_2_HPO_4_, and 1.8 mM KH_2_PO_4_ to 18 MΩ Millipore water. To achieve isosmotic buffers at different pH we prepared Universal Buffer 4 (UB4) in-house as described previously at 20 mM HEPES, 20 mM MES, 20 mM sodium acetate, and 137 mM NaCl to 18 MΩ Millipore water [54]. Methacrylic anhydride, anhydrous DMSO, ninhydrin, hydrindantin dihydrate, tris(2,2’-bipyridyl)dichlororuthenium(II) hexahydrate (Ru), sodium persulfate (SPS), poly(ethylene glycol) (average MW = 20 kDa) were obtained from Sigma. D_2_O (Sigma) was used as the solvent in ^1^H-NMR experiments. Other reagents, kits, and consumables are indicated below.

### Functionalization of mucin

MucMA was produced in-house though conjugating methacryloyl groups on porcine gastric mucin, type II (PGM, Sigma) -Lys and -OH residues using a procedure based on previously published literature with modifications [40, 46]. PGM was cleared by dissolving at 2 % (w/v) in dH_2_O overnight at 4 °C under constant stirring, setting the pH to 7.4 after ∼2 h using HCl, and centrifugation (4,000 × g, 45 min, 4 °C). The supernatant was collected and dialyzed (cellulose 12 kDa membrane) against ∼ 50 volumes of dH_2_O (96 h total), exchanging the water twice after 24 h and 48 h respectively. The dialyzed semi-purified PGM (spPGM) was then lyophilized and stored dry at -20 °C until further use. spPGM was dissolved in 0.25 M carbonate-bicarbonate (pH 9.0) at 1 % (w/v) over the course of 1 h (RT) with gentle magnetic stirring. MucMA is produced through the dropwise addition of 0.4 ml methacrylic anhydride per 1 gram of spPGM, unless indicated otherwise. This mixture was left to react for 2 h at 37 °C, after which the reaction was stopped through the addition of HCl. MucMA was precipitated by addition of ice-cold ethanol to 65 % (v/v), mixed thoroughly, and left at -20 °C to precipitate for 2 hours. Precipitated MucMA was collected through centrifugation (4,000 × g, 45 min, 4 °C) which was washed in ethanol before reconstituting in dH_2_O. Reconstituted MucMA was dialyzed (cellulose 12 kDa membrane) against ∼ 50 volumes of dH_2_O for 48 h exchanging the dH_2_O four times. Dialyzed MucMA was lyophilized and stored dry at -20 °C until further use. For microbiological applications, lyophilized MucMA was sterilized with ethylene oxide (EtO) ethylene oxide (Anprolene® AN74i, AN75.65, Anderson Sterilizers Inc) at ≥ 20 °C and ≥ 35% relative humidity with overnight aeration to remove residual EtO before use. Sterilized MucMA was dissolved in PBS stock aliquot solutions and stored at -20 °C for up to 4 months.

### Degree of functionalization

Degree of functionalization (DoF) was determined routinely for MucMA batches using a glycoprotein-optimized amine-reactive ninhydrin assay (Supplementary Text Section 1) which has been successful in determining DoF of methacrylated gelatin (GelMA) [55, 56]. Ninhydrin reagent, containing 2 % (w/v) ninhydrin and 0.3 % (w/v) hydrindantin dihydrate in 75 % (v/v) DMSO and 1 M sodium acetate (pH 5.2), was prepared fresh for each experiment, with the acetate buffer added immediately before use. Unreacted spPGM standards and MucMA samples were prepared in 0.05 % (v/v) acetic acid at 10 mg ml^-1^. Each sample or standard was mixed 2:1 with ninhydrin reagent and heated at 99 °C for 15 min in a thermocycler, then left to cool to 4 °C. The reaction product was added to 6 volumes of pre-chilled (−20 °C) 96 % ethanol and incubated at −20 °C for 2 h to precipitate the glycoprotein. After centrifugation using a mini benchtop PCR tube centrifuge (∼ 1 min), 200 µL of the supernatant was moved to a flat-bottom 96-well plate. Copmlete UV-VIS absorbance spectra were determined using a spectrophotometer (BioTek - Synergy Mx) and absorbance at 570 nm was used for all DoF determination following the formula depicted in Supplementary Figure 1P. All reactions were measured and carried out in technical triplicates.

### ^1^H-NMR

^1^H-NMR spectra were recorded at 20 mg ml^-1^ on a Bruker Avance NEO 400 spectrometer (400.13 MHz for ¹H) fitted with a 5 mm BBO BB/¹H/²H probe. Spectra were made at 300 K and were 265 scans. All spectra were phase and baselines correct. Spectra were analysed using MestReNova 15.0.

### Mucin methacryloyl (MucMA) hydrogels

MucMA gel precursor is obtained through solubilizing lyophilized MucMA in PBS as described above. For standard rheological measurements, MucMA precursor solutions were combined with crosslinkers sodium persulfate (SPS) and tris(2,2’-bipyridyl)dichlororuthenium(II) hexahydrate (Ru) at concentrations of 30 mg ml^-1^ MucMA, 10 mM SPS, and 1 mM Ru, unless indicated otherwise. For MucMA gels in microbiological assays, gels were routinely produced using 50 mg ml^-1^ MucMA, 2.5 mM SPS, and 0.25 mM Ru, unless indicated otherwise. MucMA solution was crosslinked through illumination with a homemade LED exposure cabinet delivering 450 nm light (30 mW cm^-2^) for 60 s (Farnell, ILC-ONA3-DEBL-SC211-WIR200, 3.05W). Gels used in microbiological assays were routinely poured in closed microcentrifuge tubes to ensure sterility throughout the crosslinking process, in which case they were crosslinked for 2 min.

4MBER gels were produced using the steps above, with minor modifications. Mainly, before gel curing a concentrated solution of MucMA and crosslinker are mixed with a concentrated stock solution of 0.2 µm filter sterilized PEG such that final concentrations of PEG, MucMA, SPS, and Ru in the suspensions are 4.5 % (w/v), 50 mg ml^-1^, 2.5 mM, and 0.25 mM, respectively. This is thoroughly homogenized and briefly centrifuged (5 s) such that any bubbles that may have formed were removed, without separating the PEG/MucMA system. 4MBER gels were poured and crosslinked within 5 min of mixing to arrest the PEG/MucMA emulsion before macroscopic phase separation into two layers. All steps outlined in this procedure are performed in the dark at room temperature, and when relevant with the appropriate aseptic technique. After gelling, the PEG phase is washed out of the 4MBER beads in excess PBS at 4 °C, which was exchanged at least thrice on separate days.

### MucMA-based hydrogel bead production

To obtain MucMA beads of different sizes two main procedures were developed, namely, extrusion dripping and bead production through a flow focussing device. First, a PMMA flow focussing device (0.5-mm orifice junction) was designed and developed in-house capable of generating MucMA droplets from viscous MucMA gel precursors solutions (Supplementary Figure 9). PEEK connectors and ferrules, PTFE tubing (inlet 0.8/1.6 mm ID/OD; outlet 2/3 mm ID/OD) and an open hardware programmable syringe pump described by [57] were used to control flow of the aqueous and continuous phase solutions at flowrates of 50 µl min^-1^ and 250 µl min^-1^ respectively. Droplets of a MucMA gel precursor solution containing 50 mg ml^-1^ MucMA, 2.5 mM SPS, and 0.25 mM Ru (prepared in PBS as described above) were then formed in the homemade flow focussing device using 5 cSt polydimethyl siloxane polymer (PMX-200 Silicone Fluid, Dow) with 10% cyclopentasiloxane and trimethylsiloxysilicate resin (DOWSIL™ RSN-0749, Dow). Droplets were either (i) funnelled through a 2 min borosilicate-PTFE delay array placed inside of the LED cabinet or (ii) directly collected in a continuous phase containing tube. Alternatively, using the extrusion dripping approach ungelled MucMA solution was extruded from a syringe (250 µl min ^-1^) and PTFE tube (0.8/1.6 mm ID/OD) directly into a collection bath containing 20 ml oil phase. The oil phase was carefully decanted and the beads were exposed to (additional) crosslinking through LED exposure for 2 min. MucMA beads were suspended in PBS at approximately 1:5 bead:liquid volume ratio. Suspensions were centrifuged (200 × g, 5 min, RT) to separate oil from the aqueous phase.

The top oil layer and PBS were decanted and the beads were suspended again in fresh PBS, followed by another round of centrifugation and oil removal. In case the oil phase was particularly difficult to remove, beads were occasionally washed once more before washing with surfactant. MucMA beads were then suspended and washed in PBS + 0.1% Tween 80 (1:5 bead:liquid volume ratio) for 15 min. The liquid was decanted from the suspended beads, which was followed by four washing steps in excess PBS. 4MBER beads were subjected to additional washes to allow for PEG diffusion out of the network, as described above. All 4MBER beads in this study were prepared by extrusion dripping. We avoided methods that produce smaller beads because we expected those beads to be too brittle to keep their morphology during microbial cultivation or mechanical disruption. To prevent coalescence before crosslinking, 4MBER droplets were dripped into a physically segmented bath. The resulting beads were robust enough to be handled with serological pipettes whose tip diameter exceeded the bead size. Pipetting through narrower tips, however, immediately broke the bead network apart. MucMA beads, by contrast, were elastic enough to withstand shear through narrow openings.

Beads produced in this study were stored at 4 °C or were flash-frozen in single-use aliquots at -80 °C which caused freezing-induced porosity but maintained overall bead morphology. Size distributions were determined for three independent production batches per bead generation method. Large bead (3.8 mm) suspensions were dispersed as a monolayer and imaged as exemplified in Figure 2H on a transilluminator. Small bead (1 mm) suspensions were dispersed in a monolayer and imaged as exemplified in Supplementary Figure 9 using a stereomicroscope. Bead sizes were obtained using Fiji and are reported as Feret diameters.

### Microrheological characterization using diffusion wave spectroscopy

The viscoelastic properties of the MucMA gels were measured by diffusing wave spectroscopy (DWS) on a DWS RheoLab (LS Instruments) with laser wavelength λ = 685 nm. Before crosslinking, polystyrene tracer particles (460 nm diameter) were added to the concentrated precursor solution at a final particle concentration of 2 % (w/v) in the gel. 150 µL of this mixture was pipetted into a 1 mm glass cuvette and crosslinked *in situ* as described above. All handling was done at RT and protected from light to prevent (premature) gelation. The scattered light was collected in transmission geometry at 25 °C. Intensity autocorrelation functions were recorded for 60 s with the correlator (short lag times), followed by 60 - 120 s with the two-cell echo technique (long lag times). The particles’ mean squared displacement (MSD) was calculated from the field autocorrelation function. The storage (G’) and loss (G”) moduli were then obtained from the MSD and the tracer particle diameter using the generalized Stokes–Einstein relation, in the instrument software (LS Instruments). Three gels were measured independently, once each.

### Macrorheological characterization using bulk rheology

Bulk rheological properties of MucMA hydrogels were measured on an MCR 302 rheometer (Anton Paar, Graz, Austria) with a 50 mm, 1° cone-plate geometry (CP50-1) and a Peltier-controlled bottom plate with fine sandpaper taped on top (P-PTD200/AIR), using RheoCompass software (v1.34). For each gel, 1.8 ml of precursor solution (∼ 2 mm thick) was crosslinked in a 35 mm dish by LED exposure, then loaded with a stainless steel spatula onto the rheometer’s sandpaper-covered lower surface for testing. Flow behaviour was first measured with a shear rate ramp from 0.01 to 500 s^-1^ and back to 0.01 s^-1^. Strain sweeps from 1 to 600 % were run at an angular frequency of 6.28 rad s^-1^. Frequency sweeps from 1 to 100 rad/s were then run at 1 % strain. Before each oscillatory test, samples were left to rest for 10 s. To assess time-dependent flow behaviour, viscosity was recorded at constant shear rates of 0.1, 1 and 10 s^-1^ for 60 s each. The storage modulus (G’), loss modulus (G”) and viscosity were recorded using the software. All measurements were done on three independently prepared gels for each condition. For experiments where pH or Ca^2+^ effects were screened MucMA gels were prepared in PBS and equilibrated in 10 volumes of UB4 universal buffer at the indicated pH and Ca^2+^ concentrations for 24 h, exchanging buffer twice. Unlike samples prepared for DWS, gels for bulk rheometry contained no polystyrene tracer particles. The two methods therefore report on identically crosslinked but compositionally distinct gels.

### Confocal microscopy

Confocal microscopy was performed using a Nikon A1 confocal microscope using the acquisition settings outlined in Supplementary Table 4. The work presented here makes use of SYPRO Ruby (Thermo), SYTO-9 (Thermo), and FM4-64 (Thermo) dyes at concentrations and laser settings outlined in Supplementary Table 4. For imaging various samples, we used a 20 × Plan Fluor, NA 0.75 (multi immersion), 40 × Plan Fluor, NA 1.3 (oil), 60 × Plan Apo VC, NA 1.4 (oil), which were used depending on the required maximum working distances, which particularly for the 40 and 60 × objectives were easily limiting on our relatively large beads (> 1 mm). For all measurements performed on any microscopy data, raw pixel values are used for intensity measurements.

### Pore size and void space determination using confocal microscopy

MucMA and 4MBER gels were stained using SYPRO Ruby for 30 min, after which the staining solution is exchanged and left to stain for another 60 min. The staining solution was decanted and gels were immobilized in 1 % (w/v) low melt point agarose (LMA) in PBS in a 35 mm µ-clear microscopy dish (Ibidi) and imaged using the confocal microscope as described above. For each condition we collected (i) xy-tiles to reconstruct the bead surface perimeter and internal architecture (∼ 3.5 × 3.5 mm scanning area), (ii) high z-resolution z-stacks (634.56 × 634.56 micron scanning area, 100 microns depth, 2.5 micron z-step) from the surface into the bead bulk to reconstruct internal architecture and obtain trabecular thickness and spacing, and (iii) and 3 high xy-resolution z-stacks from the bulk gel interspaced by 30 microns each to estimate void space (634.56 × 634.56 micron scanning area). All conditions were measured in triplicate gels.

Confocal z-stacks were analysed in Fiji [58] using custom macros where all samples share a consistent processing pipeline such that thresholding is consistent across samples. Each stack was down sampled in xy to 1024 px width (block averaging), followed by hot pixel removal. A constant detector offset was subtracted from every image and negative values were set to zero. A border of 3 % was cropped from each edge to exclude scan-field shading. Images were smoothed with a Gaussian filter of fixed physical width (σ = 1 µm), so the same length scale was probed whatever the pixel size. Each slice was then thresholded at 0.6 × its own mean intensity. Absolute brightness varied between beads acquired with identical laser, detector and pinhole settings. We considered several thresholding strategies, but each worked well for either high- or low-void-space gels and produced artifacts in the other. A single fixed threshold could not be applied across all gels without adjusting individual samples by hand. Because the gels are structurally complex, vary from one to the next, and differ in their optical properties, we normalised each image to its slice mean instead of using a fixed threshold. This made the segmentation comparable across the whole dataset. Void space was defined as the percentage of pixels below this threshold, averaged over all slices of a stack. Group differences were confirmed to be robust over a threshold range of 0.5 – 0.75 × the slice mean, where the void space plateaued at the same level irrespective of the threshold used (Supplementary Figure 17). Our 60 % threshold, which was among the more conservative, was derived from an analysis on flash-freezing induced pores in 1 mm beads where pore edges were more consistent and less ambiguous to the observer, and could serve as a benchmark.

For pore size (trabecular spacing and thickness), stacks were first resampled to isotropic voxels of 0.5 µm (area-averaged) before offset subtraction, cropping, smoothing and thresholding, which were done as above. The resulting 3D binary masks, with void space as foreground, were analyzed using BoneJ2 v7.2.2 [59] using the local thickness method [60]. Mean trabecular thickness (Tb.Th) of the void phase was reported as pore size, and mean trabecular spacing (Tb.Sp) as fibril fibril thickness. Stacks with mean void spaces below 0.7% contained no apparent continuous pore network, or is obscured through the confocal optical resolution limit, so they were excluded from thickness analysis. Their void space values were still reported.

Segmented z-stacks were visualized as top-down, depth-coded volume renders using a custom Python script using packages NumPy, SciPy v1.18.0, Matplotlib, Tifffile v2026.6.1 and Pillow v 12.3.0, with voxel spacing taken from the image metadata [61–63].

### Bacterial culture

Strains part of our test panel listed in Supplementary Table 3 were routinely grown anaerobically (1.5% H_2_, 5% CO_2_, balance with N_2_) in a Coy Laboratory Anaerobic Chamber (neoLab Migge GmbH, Heidelberg, Germany) at 37 °C on agar plates in each strains respective preferred medium, inoculated from -80 °C glycerol stocks and grown 1 – 3 days depending on the species (Supplementary Table 3). The fluorescent and motile *Escherichia coli* (cfp) strain (lineage MG1655) used for initial crosslinker biocompatibility testing and initial microscopy testing was grown and maintained aerobically at 37 °C with overnight incubations using LB medium. Before an experiment the panel strains are inoculated into precultures from a single colony into their mucin-free media and incubated for 48 h. For *A. muciniphila* a mucin-free medium was selected such that PGM did not interfere with MucMA interactions [64, 65]. Media compositions for all media used in this study may be found in Supplementary Table 5. PGM purification (to obtain pPGM) was carried based on procedures as previously outlined [64, 66]. Briefly, a 2% w/v suspension of type II PGM (Sigma) was prepared in PBS, adjusted to pH 7.2 with NaOH and stirred overnight at 4°C. The solution was centrifuged (8000 × g, 45 min, 4 °C) and the supernatant was precipitated with ice-cold ethanol at a final concentration of 60 % (v/v) for 2 h at 4 °C with stirring. The precipitate was collected through centrifugation (8000 × g, 45 min, 4 °C). The pellet was allowed to air dry and then dissolved in dH_2_O water and excessively dialyzed (MWCO 12kDa) against dH_2_O water for two days at 4 °C, with 2 changes of the dialysis water, followed by lyophilization. pPGM was stored dry at 4 °C. Before use, any growth media for anaerobic fermentations that is sterilized and prepared is stored under anaerobic atmosphere.

### Crosslinker biocompatibility characterization

Growth inhibition by the photo crosslinking components was assessed for members of the GIT commensal panel. Strains were maintained and precultured as described above in their respective mucin-free preferred medium. Growth media containing crosslinkers were prepared at the appropriate concentrations of each crosslinker individually or in combination to achieve levels used in MucMA crosslinking, and more dilute concentrations. When required solutions were exposed to LED for 1 min in order to simulate gel crosslinking. Media containing crosslinkers was inoculated in 96-well plates through passaging 1:20 and wells were covered with mineral oil before placing in a plate reader set to 37 °C where absorbance (OD_620 nm_) was read every 10-15 min, with medium shaking between every read. All handling was done under light-limiting conditions to avoid unwanted radical generation. Each condition was run at least in duplicate, and LED exposure only occurred before cells were introduced.

### Microbially-interfaced MucMA bulk cultivation

For bulk-interfaced microbial growth on MucMA substrates, MucMA bulk gels ranging volumes between 50 - 100 µl were routinely poured and cured in 2 ml microcentrifuge tubes, which were exposed to 10 volumes of PBS overnight. PBS was decanted and gels were immersed in 10 volumes of microbial growth medium and inoculated using precultures of each species as described above. Negative control gels were always included for all media conditions, which acted as blanks for OD measurements. Gels were incubated without agitation at 37 °C for 48 h. Before determining OD, the liquid phase was thoroughly resuspended and gel surfaces were washed (when relevant) using the pipette. Absorbance was sampled and measured using a plate reader (OD_620 nm_) in technical triplicate for each condition at regular intervals, where gels were never measured twice and different timepoint measurements represent different replicate gels sampled at different time intervals. Each gel was inoculated in triplicate tubes for each condition.

### Microbially-interfaced MucMA bead cultivation

For bead-interfaced microbial growth, MucMA beads were routinely prepared as described above. Unless indicated otherwise, all 1 mm MucMA bead fermentations outlined in this publication employed flash-frozen 1 mm MucMA beads stored in single-use aliquots at -80 °C. Large MucMA bead fermentations were exclusively performed on beads stored at 4 °C. Before use in microbiological culture, beads were equilibrated at room temperature under appropriate atmosphere in PBS or the relevant culturing medium overnight. The storage solution of beads suspensions was decanted and beads were equilibrated in the culturing media for ∼ 1 h, after which the liquid phase was decanted and replenished. Beads were inoculated at fixed concentrations within different experiments. 1 mm and 3.8 mm beads could be dispensed using serological pipettes, typically to concentrations of 25 and 3 beads in 1 ml of culturing medium for both bead types respectively. Bead suspensions are inoculated through passaging a preculture at 1:20 as described above. Gels were incubated without agitation at 37 °C for 48 - 72 h. *A. muciniphila* was grown for 48 h to mitigate the risk of *A. muciniphila* degrading all 1 mm beads, which occasionally happened to 72 h fermentations (exemplified in Supplementary Figure 11D).

### Biofilm visualization using confocal microscopy

Biofilms on MucMA bead surfaces were imaged utilizing confocal microscopy. First, fermented beads were retrieved after incubation and tubes were gently mixed by flipping the tube up and down. Beads drop to the bottom of the culturing tube, and the liquid phase volume was carefully decanted. The beads were gently washed in 4 volumes of PBS. After removing the final wash, beads were transferred to a 35 mm µ-clear microscopy dish (Ibidi), where they were immobilized in SYTO-9 or FM4-64 containing 1 % (w/v) LMA/PBS equilibrated at 37 °C as to not disturb the biofilm with excessive heat during immobilization. Samples were immediately imaged using confocal microscopy as outlined above. In general, biofilms could be easily distinguished from MucMA beads which have considerable fluorescence, but larger contaminant-particles that come from largely heterogeneous and impure PGM are still able to make their way into the final MucMA bead product. We find that SYTO-9 stains these structures strongly, but are not indicative of microbial growth as gels are extensively sterilized and negative controls do not produce any growth even after prolonged month-long storage at 4C and subsequent cultivation spanning 2 weeks (longer is not tested). MucMA fluorescence is used to distinguish the bead surface from the liquid phase. Biofilms formed on 4MBER beads could also be imaged, though be it with some additional limitations. 4MBER beads themselves have limited penetration depth, which we suspect is due to the porous nature causing additional light diffraction (Supplementary Figure 17). This phenomenon seems to be much more extreme when gels were incubated with *A. muciniphila*, which formed dense confluent biofilms along all outer-facing 4MBER mucin fibrils which we suspect increases light diffraction to a degree where we could not image the bulk-phase of the bead and were limited to the outer-facing fibrils on the edges.

Three-dimensional renders of gels and adhered microbes were created in Fiji. Bacterial cells and MucMA were thresholded to generate two binary masks containing the bead edge outline and microbes. Bead edge outlines were cleaned up (i.e., filling holes), which were then overlaid and rendered as a binary 3D volume of cells and gel using BigVolumeBrowser (v0.2.5) [67].

### Crystal violet assay

Bulk microbial adhesion to MucMA beads was quantified by crystal violet (CV) staining. Flash frozen single-use stocks of MucMA beads (1 mm) were prepared, washed and equilibrated as described above and suspended in the relevant growth medium at 50 beads ml^-1^. Each suspension was inoculated directly from a single colony and incubated statically at 37 °C for 72 h under the appropriate atmosphere. All conditions were run in triplicate tubes, and uninoculated bead suspensions were processed in parallel as blanks. After incubation the liquid phase was decanted and the beads were washed in four volumes of PBS, with all replicates washed simultaneously so that handling time was approximately equal across conditions. Replicate sets were then stained one set at a time. Beads were covered with 300 µl 0.9 % (w/v) NaCl followed by 300 µl 0.1 % (w/v) crystal violet in 0.9 % (w/v) NaCl, giving a final staining concentration of 0.05 % (w/v), and stained for 1 min at room temperature. The staining solution was aspirated and discarded and the beads were rinsed with 1 ml dH_2_O repeatedly until the rinse ran clear. Bound dye was solubilized in 500 µl 96 % (v/v) ethanol containing 0.05 % (v/v) Tween-20 for 30 min at room temperature on a rolling shaker. The eluate was retrieved in technical triplicate and absorbance was read at 590 nm on a plate reader (Multiskan FC). Absorbance is reported after blank-bead subtraction, and adhesion was tested against the blank by one-sample t-test.

### Absolute MucMA adhered cell count quantification on z-stack small bead edges

Absolute single-cell occupancy of the bead interface was determined from confocal z-stacks of SYTO-9-stained beads. For each bead, a stack spanning the outer bead edge was acquired at a magnification sufficient to resolve individual cells while retaining enough cells per field for reliable counting. Adhered cells were quantified in Fiji. Stacks were first thresholded stringently, using a cutoff of four-fold the mean intensity of the bead interior. Because *A. muciniphila* cells adhere to the bead edge oriented along z, the thresholded stack could be reduced to a single maximum intensity projection without cells overlapping in projection. The bead edge was then masked, speck noise was removed by size filtering (0.5 µm), and adhered cells were counted by particle analysis. We included sterile NC beads to simulate background noise of micron-sized structures that are present in the MucMA material and stained by SYTO-9. Bead surface areas were estimated from loosely thresholded binary masks of bead-microbe stacks which contains sampled bead geometry. Liquid-exposed bead surface area was estimated using custom python scripts (NumPy, SciPy v1.18.0, scikit-image v0.26.0, Tifffile v2026.6.1), with voxel dimensions read from the binary stack image metadata [61, 62, 68]. The largest 26-connected component was retained, interior holes were filled, and in-plane objects below 1 % of the bead cross-section were discarded. Masks were smoothed with a Gaussian filter of fixed physical width. A triangulated isosurface was generated at the 0.5 level using the marching cubes algorithm [69]. Frame artefacts were removed at frame edges in cases where the bead was cut by the field of view. A half-slab correction was added where the bead was truncated by the first or last slice. Areas (µm^2^) and log transformed cell-adhered densities derived from area and cell counts per bead are reported as mean ± SD, from 3 beads per condition. To investigate orientation of cells on MucMA surfaces we used BoneJ2 v7.2.2 [59] 3D particle analyser tool on thresholded z-stacks directly.

### Z-stack derived global bead edge-intensity quantification

Global microbial signal at the bead edge was approximated across confocal z-stacks of SYTO-9-stained beads (60 µm deep, 1 µm steps, unless indicated otherwise) using custom Fiji and Python scripts. Beads were segmented slice by slice and circle ROIs were fitted around the bead parameter. In the case of *A. muciniphila*, ROI line followed a non-circular path around the bead perimeter as these beads lost their roundness after fermentation.

Raw pixel intensities were measured in a ring from 20 µm outside to 20 µm inside the bead perimeter. Two 60 × 60 µm background regions were placed in the bead interior and one in the liquid phase. For each slice, the threshold was set at twice the median intensity of the bead-interior region. We then recorded the percentage of pixels at or above this threshold in the edge band and in the liquid-phase region. Bead-edge intensity was expressed as the band percentage minus the liquid-phase percentage. Values were averaged per bead, and all masks and regions were checked visually against overlays. Final averaged values were blanked against NC beads processed identically, before display.

### Image-based microbial bead coverage quantification for *Akkermansia muciniphila*

Microbial coverage of the bead edge was quantified from edge-crossing intensity profiles of single image planes (Supplementary Figure 15). Fermented 3.8 mm MucMA beads were xy tile imaged in z-stacks, such that any derived metrics can be averaged across each stack within a bead. For each z-slice, bead perimeters were masked using Fiji. Every mask was checked against an overlay of the outline on the raw image. Intensity was always measured around the bead perimeter on the unprocessed raw image. Sixty sampling bands, each 50 µm wide, were placed at equal arc length around the bead outline pointing outward from the bead centroid. After initial placement each band orientation was optimized along the local edge such that it does not measure the edge at an angle. Bands ran from 200 µm inside the bead to 100 µm outside it, were straightened, and were averaged across their width to give one profile per band. Bands whose anchor point lay within 100 µm of the image border, or that extended beyond the image, were discarded.

Profiles were analysed with a custom Python script. For each image, a log-normal background distribution was fitted to the pooled intensities of all its profiles between 100 and 200 µm inside the bead edge, representing MucMA bulk gel fluorescence. On each profile, the bead edge was located as the largest downward intensity step, after spike removal with a Hampel filter. The highest peak within ± 50 µm of that edge was then found on a Savitzky–Golay-smoothed profile (prominence ≥ 1 local robust SD, width ≥ 2 samples), and its intensity was converted to a Z-score against the image’s background distribution, Z = (ln I − μ)/σ. A profile was counted as colonized when Z > 2.5. For each image we report the mean fraction of colonized profiles across all slices and the mean median peak Z across all slices.

### CFU quantification on bead surfaces

Viable bead-associated cells were enumerated after enzymatic release from the mucin scaffold. Trypsin-EDTA (0.25 %) (Thermo) was transferred into the anaerobic chamber on ice 2 h before the procedure and then hold at 37 °C with the lid open for 30 min to allow residual oxygen to escape. MucMA bead fermentations (3.8 mm, 3 beads in 1 ml) were washed as described above. Briefly, the culture supernatant was removed and the beads were washed four times in excess PBS to remove planktonic cells. Beads were covered with 0.5 ml of the pre-reduced trypsin solution and simultaneously disrupted by repeated pipetting to homogenize the sample approximately 10 times. Digestion proceeded for approximately 7.5 min per condition at 37 °C and was stopped by adding 0.5 ml Columbia medium containing 0.5 % (w/v) pPGM supplemented with cOmplete protease inhibitor (Roche) and 10 mM CaCl_2_ which was added to protect cells from any excessive EDTA that was introduced through the protease inhibitor and trypsin solution. A ten-fold dilution series (undiluted - 10^5^) were prepared in PBS and 5 µl of each dilution was spotted onto a gridded agar plate of the corresponding medium in technical triplicate. Plates were incubated anaerobically at 37 °C for 72 h after which colonies were counted. Counts are expressed as CFU per bead and were obtained for three separate MucMA bead fermentations.

### Cell morphology quantification on 4MBER beads

Morphometry of bead-attached *A. muciniphila* was performed on single confocal slices taken at the bottom face of FM4-64-stained beads, where attached cells lie close to a single focal plane (634 × 634 µm) against the coverslip-facing gel surface. Cell outlines were segmented in Fiji using the FM4-64 channel which was thresholded on raw intensities with a fixed pixel value lower threshold applied identically to all images. The resulting binary masks were cleaned with a median filter followed by one erosion and one dilation (Supplementary Figure 18). This removed isolated noise pixels and separated thin connections between neighbouring cells. Particles were then detected with Analyze Particles (minimum size 1 µm^2^, circularity 0– 1), excluding objects that touched the image border. For each cell, area, perimeter, fitted-ellipse axes, shape descriptors (circularity, aspect ratio, roundness, solidity) and Feret and minimum Feret diameters were recorded in µm. Particle measurements were then processed in Python. To restrict the analysis to (mostly) single cells, particles larger than 20 µm² were excluded, to deal with clusters of clumped cells. The Feret diameter of the remaining particles was used as a measure of cell length. Data are reported as median population metrics per bead ± SD from three separate beads.

### Mucolytic activity assay

Mucolytic activity assays were performed on fluorescent-bead loaded MucMA gels against either monoculture-derived cell-free extracts (CFE) or actively growing cultures. CFE was prepared from saturated 48 h cultures from their respective species in mucin-free growth medium. Cells were harvested by centrifugation (10,000 × g, 20 min, 4 °C). The supernatant was discarded and the pellet was resuspended in an equal volume of reaction buffer (50 mM Tris HCl pH 7.4, 100 mM NaCl in 18 MΩ Millipore water) and centrifuged again. The supernatant was removed and the washed pellet was resuspended in approximately 0.05 volumes of reaction buffer such that a concentrated cell suspension is obtained. The concentrated cel suspensions were lysed by bead beating (4 × 4 mm glass beads and 500 mg 0.5 mm zirconia beads) in 1 ml aliquots (Homogenizer HOG-024, MRC Lab Ltd., U.K., 30 s on, 1 min on ice, 3 cycles, 7.0 m s^-1^). Lysates were clarified (20,000 × g, 10 min, 4 °C), pooled and filter sterilized (0.2 µm). Total protein was determined through the Pierce™ BCA Protein Assay (Thermo Scientific), and the CFE was adjusted with reaction buffer to the desired concentration for the fluorescent bead release assay.

Loss of MucMA network integrity was followed as the release of embedded fluorescent microspheres into the supernatant. Gels of 50 µl (50 mg ml^-1^ MucMA, 0.25 × crosslinker) containing 0.1 % (w/v) fluorescent polystyrene microspheres of 1 µm diameter (Micro Particles GmbH, PS-FLuoOrange-Fi296, ex/em 530/607 nm) were cast and crosslinked in 1.5 ml microcentrifuge tubes as described above. Gels were cast the day before the assay and dialyzed against 20 volumes of reaction buffer, which was exchanged once after approximately 8 h, to remove unincorporated microspheres and residual initiator. The assay started approximately 24 h after casting. All handling was performed aseptically and under light-limiting conditions. The assay was started by layering 250 µl of sample (CFE) onto each gel. Reaction buffer alone was used as a technical negative control which represents passive microsphere release, and tubes were incubated at 37 °C with shaking at 200 rpm. Each condition and each timepoint was assayed on three independently cast gels, which were sampled destructively so that no tube was sampled more than once. At each timepoint samples were thoroughly mixed by shaking experimental and control tubes and flipping up and down. For each tube the supernatant was removed and read in technical triplicate on a plate reader (BioTek - Synergy Mx; bottom reading, ex 530 (9) nm, em 607 (9) nm) using variable gain. Within all experiments a consistent gain was used to make conditions easily comparable.

Loss of bead integrity was also measured during exposure to actively growing cultures. MucMA beads (40 mg ml^-1^ MucMA, 0.25 × crosslinker) containing 0.1 % (w/v) fluorescent microspheres were prepared by extrusion dripping as described above, with all handling done in the dark. Before use, beads were stored anaerobically at room temperature for at least one week in PBS, which was exchanged once midway, to remove unincorporated microspheres and to equilibrate the beads to anaerobic conditions. One bead was added per 1 ml of medium and equilibrated for ∼ 15 min, and exchanged with fresh medium. The microsphere-loaded MucMA bead and growth medium was then inoculated 1:50 (v/v) from a 48 h preculture. Cultures were incubated anaerobically at 37 °C with shaking (120 rpm) for 72 h, with at least three biological replicates per condition. Non-inoculated beads in the same medium served as controls for passive microsphere release. After incubation, the liquid phase was collected and its fluorescence read in technical triplicate as described above. The same samples were then clarified (20,000 × g, 15 min, 4 °C) to pellet cells and microspheres, and the supernatant was read again. This gives a sample-specific medium blank, which accounts for changes in medium autofluorescence caused by microbial growth. Microsphere-derived fluorescence was calculated for each sample as total minus clarified fluorescence. Net release was then calculated by subtracting the microsphere-derived fluorescence of the non-inoculated controls, which were blanked the same way.

Mucolytic assay technical triplicates could occasionally contain outliers. These outliers were only removed if it was detected by Grubbs’ test at alpha < 0.05. Outlier removal was applied very sparingly and only in extreme cases. We suspect that small fragments of gel containing high concentrations of beads could break off during sampling and end up in timepoint samples.

### Phase diagram

Phase diagrams were measured using the cloud point titration method [70]. pPGM was used rather than MucMA as their preparation is largely synonymous, whereas MucMA was considerably more valuable. Briefly, starting from a known mass of a concentrated solution of pPGM, a concentrated solution of PEG was weighed while being added dropwise and vortexed until the solution becomes cloudy. Then, water was weighed while being added dropwise and vortexed until the solution becomes clear again. These steps were repeated for each point of the diagram. pPGM viscosity and natural turbidness contributed considerably to difficult to interpret suspension cloudiness, therefore we consider the obtained curve indicative of the biphasic region rather than a precise binodal. During 4MBER generation at different PEG concentrations, we could replicate the cloud point obtained in the phase diagram curve at constant MucMA (50 mg ml^-1^), which required at least 3.5 % (w/v) PEG, with 2.5 and 3 % (w/v) being insufficient to induce phase separation.

### MucMA bead faecal fermentation and DNA extraction

Large MucMA beads were prepared by the standard extrusion method. Faecal material came from a single healthy donor from a Parkinson’s disease cohort fecal library who was not taking antibiotics. The faecal sample from one healthy donor was provided by the Movement Disorder Center, Rush University Medical Center (Chicago, IL, USA), collected for other research under IRB protocol ORA# 22072703 (ClinicalTrials.gov NCT04512599). Informed consent was obtained from the donor by the originating institution, and the sample was transferred to the University of Amsterdam under a material transfer agreement for research use.

Faeces were solubilized directly in mGAM medium (modified Gifu Anaerobic Broth, HIMEDIA) to a final concentration of 2.5 % (w/v), and this inoculum was aliquoted over the culture conditions. Weighing, aliquoting, and the fermentations were run anaerobically at 37 °C with shaking at 125 rpm. Two conditions were set up in parallel: a tube without beads, which provides a bead free reference culture, and a tube containing 5 large (3.8 mm) MucMA beads per ml of culture, giving a bead-associated community and the liquid surrounding it. Each time point was sampled from its own tube, so that no culture was opened more than once. Cultures were sampled at 0, 16, 24, 40, 48 and 72 h after inoculation. At each time point the liquid phase of both tubes was collected and separated into a pellet for subsequent DNA extraction and sequencing. The beads were thoroughly washed four times in 1 vol of PBS, and pelleted for sequencing. Among our NC samples, we sampled at 72 h the bead-containing medium-only control, whose beads were retrieved and pelleted for sequencing in identical matter to any other bead sample. Pelleted samples for sequencing were stored at -80 °C until DNA extraction.

Pellets were lysed by bead beating following a previously described procedure, with minor modification [71]. Briefly, pellets were suspended in 750 µl lysis buffer (500 mM NaCl, 50 mM Tris-HCl, 50 mM EDTA, 4 % SDS, pH 8.0) and combined with beads (4 × 4 mm glass beads and 500 mg 0.5 mm zirconia beads). Samples were lysed and homogenized in a bead beater (Homogenizer HOG-024, MRC Lab Ltd., U.K., 7.0 m s^-1^) for three cycles of 30 s bead beating with 1 min cooling samples on ice. Lysates were incubated at 95 °C for 15 minutes vortex the samples gently every 5 min. Lysates were clarified (20,000 × g, 15 min, 4 °C), the supernatant was transferred to a fresh microcentrifuge tube, and combined with 200 µl of 10 M ammonium acetate and incubated on ice for 10 mins. Samples were clarified (20,000 × g, 10 min, 4 °C) and combined with 1 volume of 100 % isopropanol. Samples were incubated on ice for 60 s, and pelleted (20,000 × g, 10 min, 4 °C). The supernatant was discarded and the pellet was washed thoroughly with 700 µl 70% ethanol, after which it was pelleted as described above for 5 min. The pellet was dried completely and DNA was dissolved in TE buffer (10 mM Tris-HCl, 1 mM EDTA, pH 8.0). DNA was nanodropped and ran on TAE agarose gels to verify DNA quantity and quality. NC bead DNA extraction did not contain any DNA visible on agarose gels, but was sequenced regardless to account for DNA contamination that may have come from the PGM substrate. Samples were stored at -80 °C until the time of sequencing.

### 16S amplicon sequencing and taxonomic assignment

Samples were sequenced by Biomarker Technologies (BMK) GmbH (BMKGENE, Münster, Germany) using V3-V4 16S rRNA gene Amplicon sequencing on the Illumina NovaSeq 6000 platform (Illumina, CA, USA) using paired-end 250 bp. Raw sequencing data were processed in-house in QIIME 2 (v2026.10) [72]. Reads were trimmed using primer sequences targeting the V3–V4 region of the 16S rRNA gene (338F: 5’-ACTCCTACGGGAGGCAGCA-3’; 806R: 5’-GGACTACHVGGGTWTCTAAT-3’) [73], allowing a maximum error rate of 0.1. Read pairs without a detectable primer were discarded, as were reads shorter than 200 bp after trimming. Trimmed reads were then denoised with DADA2 [74]. Forward and reverse reads were truncated at 225 bp, and sample composition was inferred with pseudo-pooling. Within DADA2, reads were quality filtered, paired reads were merged and chimeras were removed, all with default parameters. For taxonomic assignment, we built a curated reference database from the (at the time of writing) latest SILVA release 138.2 (SSU Ref NR99) [75] using RESCRIPt [76]. Briefly, we removed sequences containing five or more ambiguous bases or homopolymers of eight or more nucleotides. We removed sequences shorter than a minimum length for their domain: 900 bp for Archaea, 1,200 bp for Bacteria and 1,400 bp for Eukaryota. The remaining sequences were dereplicated. The 338F/806R amplicon region was then extracted with q2-feature-classifier [77], and the extracted reads were dereplicated again. Each ASV was assigned a taxonomy using QIIME2’s naïve bayes classifier in q2-feature-classifier [77] (scikit-learn v1.7.1) using default parameters and a classifier trained using our own curated SILVA reference database as described above. Non-target taxa (Eukaryota, Chloroplast, Mitochondria or Unassigned) were removed from the feature table (n = 4 genus-level taxa). As we were working with low-biomass bead-associates samples, we characterize and account for potential DNA contamination introduced by these beads through inclusion of a no-inoculum media-only bead control (NC). Taxa were considered contaminants and removed from all samples if their relative abundance was higher in the NC than in every other sample (n = 155 genus-level taxa). These taxa made up ≤ 0.05 % of reads in all samples except BL48 (21.4 %) (Supplementary Figure 21). For ASV-level analyses, we removed ASVs that belonged to these taxa or that met the same criterion individually, but kept ASVs exceeding 0.1% relative abundance in any sample other than BL48. The NC was excluded from further analysis. Taxonomic composition was expressed as relative abundance at genus level, or at the lowest assigned rank where no genus was assigned. Analyses were performed in Python using scikit-bio v0.7.2 [78] and SciPy v1.18.0 [61]. To correct for differences in sequencing depth, samples were rarefied by random subsampling without replacement to the depth of the smallest sample (26,385 reads) [79]. Richness (observed ASVs) and Shannon diversity (natural logarithm) were calculated with scikit-bio and averaged over 1,000 rarefactions. ASVs with a relative abundance of ≥ 0.01 % in at least three samples (n = 194) were centred log-ratio (CLR) transformed after adding a pseudo count of 1, and ordinated by principal component analysis (PCA). To visualise differences between fractions independently of time, PCA was repeated on the residuals of a redundancy analysis (RDA) with time point as a categorical predictor. The variation explained by time and fraction was quantified by partial RDA. Changes in genus abundance were expressed as log_2_ fold changes, either relative to the starting sample or between beads and their surrounding liquid at each time point.

### Statistics and reproducibility

Unless stated otherwise, n refers to independently prepared gels or beads and is treated as the biological replicate. Technical replicates of the same gel, bead or well were averaged before analysis and are not treated as independent observations. For image-derived metrics the replicate is the bead, and per-cell or per-slice values were reduced to a bead-level median before testing. All experiments were performed with n ≥ 3 independent replicates, with the exception of the crosslinker biocompatibility screen (n ≥ 2).

Comparisons between more than two groups were made by one-way ANOVA followed by Tukey’s post-hoc multiple comparison test. Two-group comparisons were made by unpaired two-sample t-test, and adhesion metrics were tested against their matched blank by one-sample t-test. No correction was applied for comparisons made across separate figure panels. Significance is reported throughout as *P < 0.05, **P < 0.01, ***P < 0.001 and ****P < 0.0001. Sigmoidal and linear fits were obtained by least squares and are reported with the coefficient of determination R^2^. Statistical analysis and curve fitting were performed in GraphPad Prism 10, unless indicated otherwise. No statistical method was used to predetermine the sample size. No data were excluded from the analyses. Outlier removal was only performed on technical replicates within the mucolytic activity assay, after obtaining a significant result in a Grubbs’ test (alpha < 0.05) removing at most 1 of 3 technical replicates. The experiments were not randomized, and the investigators were not blinded to allocation during experiments and outcome assessment.

## Data availability

The data that support the findings of this study are available from the corresponding author upon reasonable request. Raw sequencing data are available on the NCBI (BioProject Accession PRJNA1580098).

## Acknowledgements

The authors thank Clint Eversen, Daan Giesen, Sven Koot, Johane Mozes and Ronald Hassing (University of Amsterdam Technology Centre) for producing and optimising the custom PMMA flow-focusing device used to generate 1 mm MucMA beads, and for their help with the electronics and calibration of the blue-light LED crosslinking chamber. We are grateful to Ronald Breedijk and Mark Hink of the Van Leeuwenhoek Centre for Advanced Microscopy (LCAM), University of Amsterdam, for their assistance and access to the microscopy platform, and to Marco Lezzerini for help with ethylene oxide sterilisation. We thank Wei Du for providing the *Escherichia coli* MG1655 (cfp) strain, DOW Chemical for a free sample of silicone oil and resin, and the Movement Disorder Center at Rush University Medical Center (Chicago, Illinois, USA) for the clinical cohort samples from which the healthy faecal sample used in this study was obtained.

## Author contributions

M.S. and S.E.A. conceived the project. M.J. and J.P. assisted in the design of experiments. M.S. and J. P. performed experiments and analysis of the data. M.S. and T.A.P. performed the wet-lab and bioinformatic analysis on the faecal fermentation pilot. M.S. and A.W.E. performed NMR experiments and data interpretation. M.S. and S.E.A. wrote the manuscript. All authors critically reviewed the manuscript and approved the final version.

